# LSP1 links amino acid storage to developmental growth, stress adaptation and adult longevity in *Drosophila*

**DOI:** 10.64898/2026.12.10.772880

**Authors:** Anindita Rao, Adarsh Andipet, Jishy Varghese

## Abstract

Organisms must balance the allocation of nutrients between immediate physiological requirements and the accumulation of reserves for future utilisation. While nutrient-sensing mechanisms that regulate growth and metabolism have been extensively characterised, how the regulation of nutrient storage itself contributes to metabolic homeostasis remains less understood. Here, we demonstrate that the fat body-derived amino acid storage protein Larval Serum Protein 1 (LSP1) influences developmental growth, adaptation to nutrient scarcity and adult physiology in *Drosophila*. Reducing LSP1 expression enhances organismal growth through a mechanism involving increased Target of Rapamycin complex 1 (TORC1) activity, accompanied by enhanced systemic insulin signalling and protein synthesis during larval development. Furthermore, LSP1 expression is sensitive to nutrient availability, and its reduction mitigates the growth-restrictive effects of dietary protein limitation and enhances larval survival during nutrient deprivation, suggesting that downregulation of amino acid storage capacity may represent an adaptive response to nutrient scarcity. The physiological consequences of LSP1 depletion persist into adulthood, with male flies exhibiting increased feeding, elevated energy reserves, enhanced starvation resistance and extended lifespan. Notably, LSP1 depletion elicits contrasting effects on TORC1 signalling across life stages, enhancing its activity during larval development while attenuating it during adulthood. Dietary and genetic manipulations further suggest that reduced adult TORC1 activity contributes to the longevity-promoting effects of LSP1 depletion. Collectively, our findings highlight how the regulation of amino acid storage capacity can modulate nutrient-responsive signalling to meet the distinct physiological requirements of different life stages. The regulation of amino acid storage contributes to developmental growth and stress adaptation, as well as to adult metabolic homeostasis and longevity.

## INTRODUCTION

Maintaining metabolic homeostasis in fluctuating nutritional environments is fundamental to organismal growth, survival and reproductive fitness (Bernhardt et al., 2020; Gillette et al., 2021; Koyama et al., 2020). Organisms employ conserved nutrient-sensing pathways and inter-organ communication mechanisms to coordinate cellular metabolism, developmental progression and physiological responses with nutrient availability (Ormerod et al., 2017; Owusu-Ansah & Perrimon, 2014). An important component of this regulation is the allocation of available nutrients between immediate biosynthetic requirements and the accumulation of reserves for future use (Chatterjee & Perrimon, 2021). Although the mechanisms governing nutrient sensing and growth have been extensively investigated, how the regulation of nutrient storage itself influences metabolic signalling and physiological adaptation remains less understood.

Holometabolous insects, including *Drosophila melanogaster*, provide an attractive model for investigating the physiological significance of nutrient allocation across developmental stages (Gillette et al., 2021; Nestel et al., 2016) . Their life cycle involves an actively feeding larval stage followed by a non-feeding pupal stage, during which extensive tissue remodelling and adult organ formation depend on nutrients accumulated during larval development (Gillette et al., 2021). Thus, larval nutrient acquisition, storage and utilisation profoundly influence developmental progression and adult physiology. Indeed, nutritional conditions experienced during larval development can have lasting consequences for adult body size, metabolic reserves, starvation resistance and longevity (Poças et al., 2022; Rehman & Varghese, 2021).

Central to the coordination of nutrient storage and systemic metabolism in *Drosophila* is the fat body, a multifunctional organ with functional similarities to vertebrate adipose tissue and liver (Arrese & Soulages, 2010). In addition to storing lipids, carbohydrates and amino acids, the fat body functions as a major nutrient-sensing and endocrine organ (Rajan & Karpac, 2025). Nutrient-dependent activation of Target of Rapamycin complex 1 (TORC1) signalling in the larval fat body regulates systemic growth through humoral signals that modulate the activity of brain insulin-producing cells and the secretion of *Drosophila* insulin-like peptides (DILPs) (Koyama et al., 2020; Delanoue et al., 2016; Géminard et al., 2009; Colombani et al., 2003). Through its storage and endocrine functions, the fat body integrates cellular nutrient sensing with systemic insulin/insulin-like growth factor signalling (IIS), thereby coordinating organismal growth and metabolic homeostasis with nutrient availability (Hyun, 2013; Bai et al., 2012).

A major class of amino acid reserves produced by the insect fat body comprises hexamerins, which are evolutionarily related to oxygen-transporting haemocyanins but have acquired specialised nutrient storage functions (Burmester & Scheller, 1997; Haunerland, 1996; Telfer & Kunkel, 1991). In *Drosophila*, these proteins, collectively referred to as larval serum proteins (LSPs), consist of two hexameric complexes: the heterohexameric LSP1, composed of LSP1α, LSP1β and LSP1γ subunits, and the homohexameric LSP2 (Akam et al., 1978; Roberts et al., 1977). LSPs are synthesised in large quantities by the fat body during the third-instar larval stage and secreted into the haemolymph, where they constitute a major fraction of circulating proteins (Valzania et al., 2024; Powell et al., 1984; Sato & Roberts, 1983). At the larval-to-pupal transition, circulating LSPs are reabsorbed by the fat body dependent on the fat body protein 1 (FBP1), providing amino acid reserves for subsequent utilisation during metamorphosis (Valzania et al., 2024; Burmester et al., 1999; Antoniewski et al., 1994).

The accumulation of LSPs during larval development is closely associated with nutritional status. Earlier transcriptomic and proteomic studies have reported altered LSP expression and reduced circulating LSP abundance in response to nutrient deprivation (Whitaker et al., 2014; Handke et al., 2013; Fujikawa et al., 2009). More recently, Valzania et al. (2024) demonstrated that hexamerin accumulation constrains the growth of early-developing organs while providing resources for the formation of late-developing adult structures, thereby coordinating temporal amino acid allocation and body allometry. Furthermore, *Drosophila* populations evolutionarily adapted to chronically poor nutritional conditions exhibit reduced investment in systemic protein storage, potentially favouring immediate developmental requirements over the accumulation of reserves (Senior et al., 2026). The importance of hexamerin utilisation in supporting tissue growth is further illustrated by the ability of *Drosophila* tumours to exploit circulating LSPs to sustain growth and alter developmental timing (Valzania et al., 2026). Together, these observations highlight the physiological significance of balancing amino acid storage with immediate nutrient utilisation.

Recent reports have also established important functions for LSPs during adulthood. Adipocyte-derived LSPs sustain TOR signalling and ovarian germline stem cell maintenance in adult females (Zike et al., 2026), while neuronal LSP2 has been implicated in the regulation of protein appetite in response to amino acid availability (Waldron et al., 2026). Furthermore, Kosakamoto et al. (2026) identified LSP2 as a mediator of nutritional memory that links larval protein availability to adult translational capacity and longevity. Complementing these observations, Wang et al. (2026) demonstrated that LSP2 functions as a nutrient-responsive feedback activator of TORC1, regulating 4E-BP-dependent translation of terminal oligopyrimidine (TOP) motif-containing mRNAs and adult lifespan. Increasing evidence also suggests that the influence of nutrient-sensing pathways on adult longevity extends beyond their cell-autonomous effects. For example, in insects, juvenile hormone (JH) has recently been discussed as a mediator of insulin-dependent lifespan regulation, linking nutritional signalling to protein homeostasis, reproduction and ageing (Chen et al., 2026). These findings open avenues to explore how developmentally regulated LSP influences nutrient signalling and metabolic regulation across life stages, beyond their conventional roles as amino acid reserves.

Despite these advances, how organisms regulate amino acid storage capacity to meet the demands of developmental growth and survival under nutrient-limiting conditions, and how these reserves influence adult physiology, remain incompletely understood. Here, we investigate the physiological consequences of manipulating LSP1 expression in the *Drosophila* fat body. We demonstrate that reducing LSP1 expression enhances developmental growth, accompanied by increased TORC1 and insulin signalling and elevated protein synthesis. Furthermore, our findings suggest that nutrient deprivation-induced downregulation of LSP expression represents an adaptive response that favours larval survival and helps preserve adult body size. Interestingly, the physiological consequences of LSP1 depletion extend into adulthood, influencing feeding behaviour, energy storage, starvation resistance and longevity. Notably, in contrast to the enhanced TORC1 activity observed during larval development, LSP1 depletion is associated with attenuated TORC1 activity during adulthood, which further suggest that amino acid storage proteins influence nutrient-responsive signalling in a life stage-dependent manner. Together, our findings highlight the importance of regulating amino acid storage capacity in coordinating metabolic homeostasis with changing nutritional and physiological requirements across life stages.

## RESULTS

### LSP1 regulate organismal size and metabolic homeostasis

We previously conducted a genetic screen to identify novel regulators of nutrient homeostasis in *Drosophila* (Pathak et al., 2021; Pathak & Varghese, 2021). In this screen, we investigated candidate genes that were differentially expressed in a genetic mutant exhibiting altered triglyceride levels and defects in insulin signalling (Varghese et al., 2010). In the present study, we extended this screen to include additional candidates that had not been examined previously. We downregulated these genes using RNAi specifically in the larval fat body and assessed the resulting phenotypes by measuring starvation resistance, triglyceride content and adult body size. This approach identified *lsp1β* (*larval serum protein 1-β*) as a potential regulator of growth and metabolic homeostasis. Fat body-specific knockdown of *lsp1β* [*cgGal4/UAS-lsp1β^RNAi^*] increased triglyceride stores in five-day-old adult male flies compared with controls (Fig. 1A). Notably, *lsp1β* knockdown male flies also exhibited markedly enhanced resistance to prolonged nutrient deprivation (Fig. 1B, 1C). Their triglyceride reserves remained higher than those of control flies throughout starvation (Fig. 1D), potentially contributing to their increased starvation resistance by providing a sustained source of energy. In addition, *lsp1β* knockdown increased adult male body weight and body length, suggesting enhanced systemic growth during larval development (Figs. 1E, F). This observation is consistent with recent findings that the sequestration of amino acids into larval hexamerin stores restricts organ growth during larval development (Valzania et al., 2024). However, LSP1β knockdown did not alter pupariation timing (Fig. S1A). As final adult body size in *Drosophila* is largely determined by the rate and duration of larval growth (Texada et al., 2020; Mirth & Shingleton, 2012; Edgar, 2006), the absence of a detectable change in pupariation timing suggests that LSP1β depletion promotes growth without prolonging larval development.

**Figure 1:**
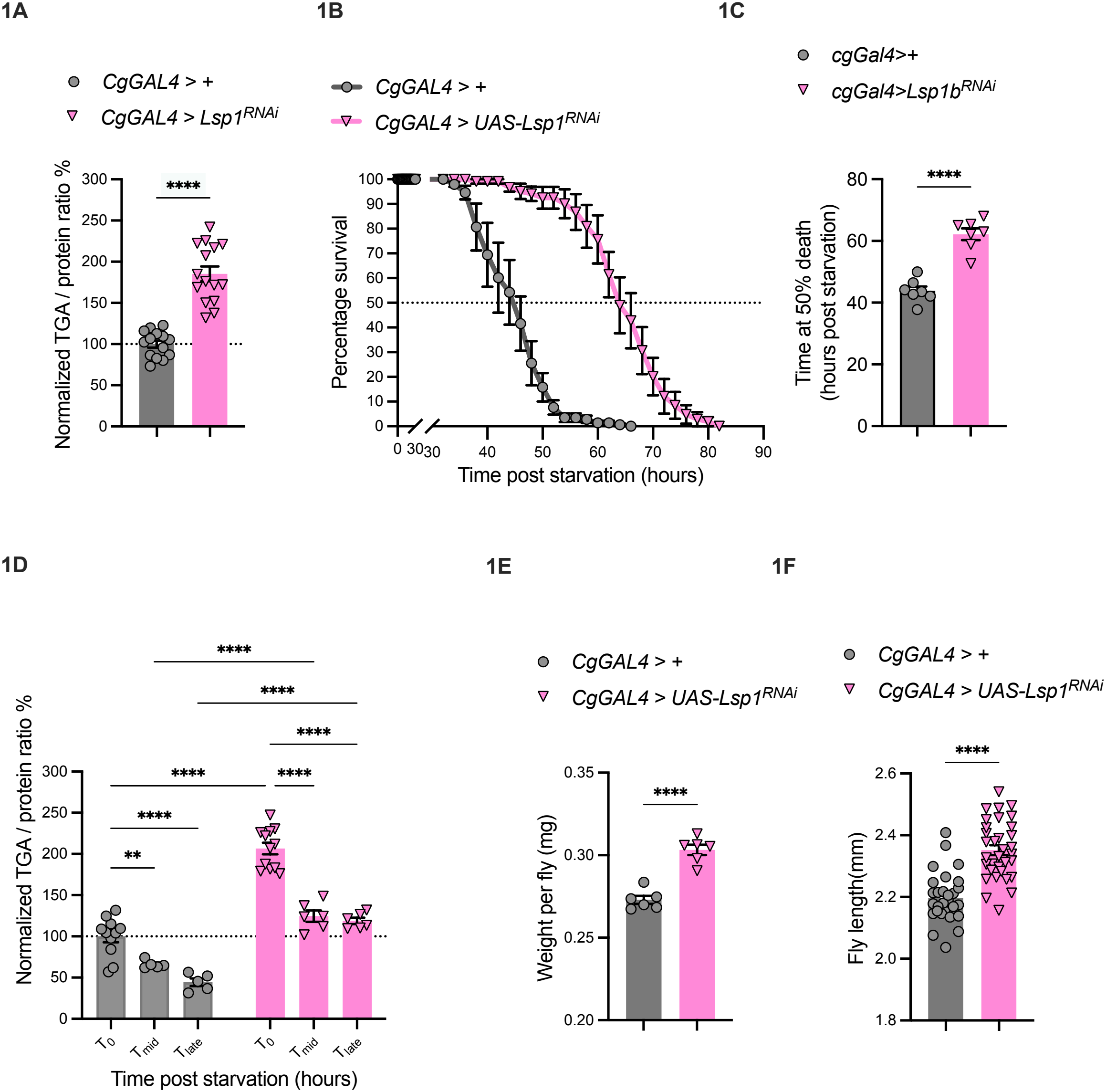
LSP1 regulates organismal size and metabolic homeostasis. **A.** Triglyceride to protein ratios of control and *Lsp1* knockdown flies normalized to average of controls (in percentage). [n = 15 for both genotypes, p < 0.0001]. **B**. Starvation stress response curve of control and *Lsp1* knockdown flies under chronic food deprivation plotted as percentage flies alive versus time post starvation (in hours) [n_control_=7, 149 flies and n_L1RNAi_=8, 56 flies] **C**. Time post starvation at fifty percent death compared between genotypes, [n = 7 for both genotypes, p < 0.0001]. **D**. Triglyceride content relative to protein levels utilization over time and normalised to average of control levels (in percentage) at T_0_ = 0 hours post starvation [n ≥ 11 per time point] , T_mid_ = 12 hours post starvation [n ≥ 5 per time point] and T_late_ = 24 hours post starvation [n ≥ 5 per time point]. **E.** Body weight per fly (in mg) of control versus *Lsp1* knockdown flies [n = 6, each data point is the average weight of independent groups of 30 flies weighed, p < 0.0001] **F.** Length per fly (in millimeters) [n ≥ 29, p < 0.0001] compared between genotypes. All data is represented as average with error bars showing SEM. ***Figs 1A, C, E** and **F** were analysed using Unpaired t-test with Welch’s correction, **Fig 1D** was analysed using Two-Way ANOVA to assess the main effects of control vs experimentals followed by Tukey’s HSD post-hoc test for multiple comparisons. Statistically significant differences are designated based on p-values, as * if p <0.05, ** if p< 0.01,**** if p < 0.0001 and ns if not significantly different*.

As *lsp1* genes are predominantly expressed in the larval fat body, with high expression levels during the third instar (Valzania et al., 2024; Graveley et al., 2011; Deutsch et al., 1989; J.-A. Lepesant et al., 1986; J. A. Lepesant et al., 1982), we assessed the efficiency of the *lsp1β* RNAi line (VDRC stock #35583) by quantifying *lsp1β* transcript levels in wandering third-instar larvae (120 h after egg laying [AEL]) using quantitative real-time PCR (qRT-PCR) method (Fig. S1B). To assess the specificity of the knockdown, we also examined the expression of the other larval serum protein-encoding genes, *lsp1α*, *lsp1γ* and *lsp2*. The RNAi line efficiently reduced the transcript levels of all three *lsp1* genes and, to a lesser extent, those of *lsp2* (Fig. S1B). Given its effect on all three *lsp1* transcripts, we hereafter refer to this line as *lsp1^RNAi^*. BLAST-based sequence alignments indicated that the RNAi construct could potentially target *lsp1α* and *lsp1γ* transcripts in addition to its intended target, *lsp1β*. However, the concomitant reduction in the expression of multiple *lsp* genes may also reflect complex regulatory interactions between these genes. Similar changes in the expression of other *lsp* genes following the depletion of individual larval serum proteins have been reported previously (Kosakamoto et al., 2026; Zike et al., 2026; Valzania et al., 2024; Roberts et al., 1984; Powell et al., 1984), suggesting complex regulatory interactions among members of the *lsp* gene family.

To further validate the specificity of the RNAi line and growth phenotype, we tested an independent *lsp1β* RNAi line targeting a different region of the transcript, which led to a comparable effect on adult body weight (Fig. S1C). In addition, RNAi lines against *lsp1α*, *lsp1γ* or *lsp2* produced comparable effects on growth, while combined knockdown of *lsp1* and *lsp2* also resulted in enhanced body weights, similar in magnitude to that observed following *lsp1* knockdown alone (Figs. S1D, E). To determine whether the growth phenotype was specific to the fat body, we examined the effects of LSP1 knockdown in other tissues; including muscle, gut enteroendocrine cells and insulin-producing cells (IPCs). These manipulations did not produce obvious growth or metabolic phenotypes, supporting a tissue-specific role for fat body-derived LSP1 in regulating these processes (data not shown). The fat body specificity of the growth phenotype was further validated using an independent fat body driver *LppGal4* (Fig. S1F).

Together, these findings identify LSP1, a fat body-derived storage protein, as a regulator of organismal growth and metabolic homeostasis in *Drosophila*. Reducing LSP1 expression in the fat body increases adult body size and triglyceride reserves, while enhancing resistance to nutrient deprivation. One possible explanation is that reduced LSP1 synthesis during larval feeding stages increases the availability of amino acids that would otherwise be incorporated into storage proteins, allowing these resources to be redirected towards growth and enhancing metabolic reserves.

### LSP1 downregulation promotes growth and survival during nutrient stress

To investigate whether LSP expression responds to changes in nutrient availability, we quantified *lsp* transcript levels in third-instar larvae subjected to 24 h of complete nutrient deprivation by transferring them to 1% agar medium at 86 h AEL and compared them with those of age-matched fed controls. Previous studies have demonstrated that the expression and abundance of larval serum proteins are regulated by dietary protein and amino acid availability (Kosakamoto et al., 2026; Valzania et al., 2024; Wang et al., 2026). Consistent with these observations, complete nutrient deprivation resulted in a substantial reduction in the transcript levels of *lsp1α*, *lsp1β*, *lsp1γ* and *lsp2* (Fig. 2A). A similar reduction was observed in larvae reared throughout development on a low-protein diet (LPD), containing half the yeast concentration (0.5×) of the normal diet (Fig. 2B). Together, these observations indicate that the expression of *lsp* genes is sensitive to both acute nutrient deprivation and sustained dietary protein restriction during larval development.

**Figure 2:**
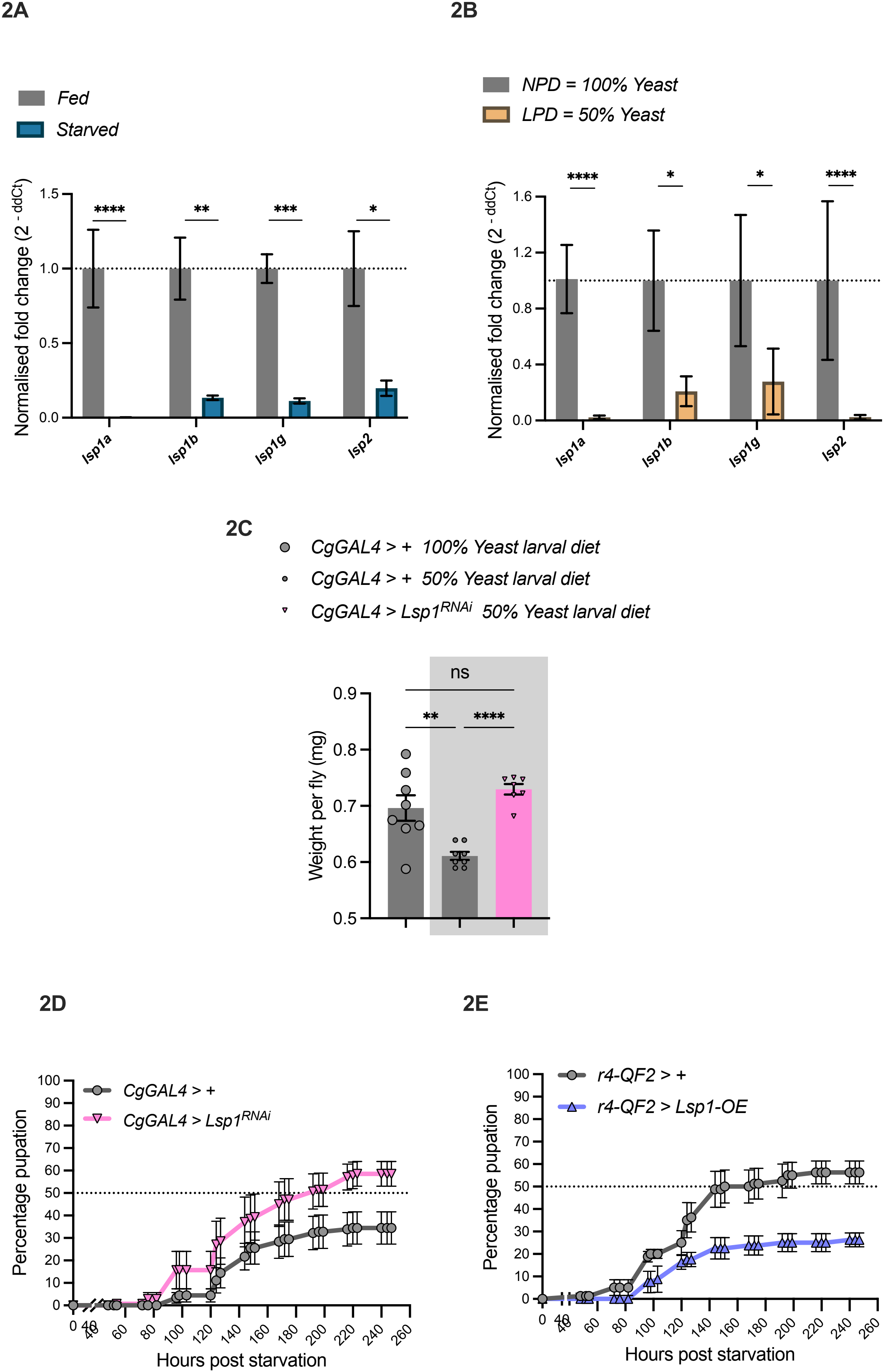
LSP1 downregulation promotes growth and survival during nutrient stress. **A.** Transcript abundance represented as fold change (2^-ddCt^) with respect to *act5c* (grey bars) as house keeping control of *lsp1alpha, lsp1beta, lsp1gamma* and *lsp2* transcript levels (blue bars) measured in normally fed larval control versus 24-hour starved larvae normalised to control average [n ≥ 3] **B**. Transcript abundance represented as fold change (2^-ddCt^) with respect to *act5c* (grey bars) as house keeping control of *lsp1alpha, lsp1beta, lsp1gamma* and *lsp2* transcript levels (yellow bars) measured in control larvae fed normal protein diet (NPD = 100% yeast, n = 13) versus control larvae fed low protein diet (LPD=50% yeast, n ≥ 8) normalised to control average [n ≥ 3] **C.** Body weight per fly (in mg) of flies eclosed from *CgGAL4* control larvae reared in normal diet (NPD) versus control and *Lsp1^RNAi^* larvae reared in low protein diet (LPD shaded grey) during development. [n ≥ 7, each data point is the average weight of independent groups of 30 flies weighed]. **D and E**. Larval starvation survival assay performed on 96h AEL aged larvae of *CgGAL4* control (grey) versus *Lsp1^RNAi^* (pink) and *r4-QF2* control (grey) and *Lsp1alpha^OE^* (violet) larvae respectively, plotted as percentage puparium formation w.r.t hours post starvation. [n = 4, 20 larvae per replicate]. All data is represented as average with error bars showing SEM. ***Figs 2A** and **B** were analysed using Paired t-test between ddCt values of controls and experimentals for every gene, **Fig 2C** was analysed using Two-Way ANOVA to check the effects of NPD and LPD on adult fly weights followed by Tukey’s HSD post-hoc test for multiple comparisons. Statistically significant differences are designated based on p-values, as * if p <0.05, ** if p< 0.01, *** if p < 0.001,**** if p < 0.0001 and ns if not significantly different*.

Dietary protein availability during larval development is a major determinant of final adult body size in *Drosophila* (Poças et al., 2022; Texada et al., 2020; Colombani et al., 2003). Consistent with this, larvae reared on LPD developed into smaller adults than those reared on a normal diet (Fig. 2C). As described earlier, reducing *lsp1* expression increased adult body weights under normal nutritional conditions (Figs. 1E, F). Given that the allocation of amino acids to hexamerin stores can constrain the growth of developing tissues (Valzania et al., 2024), we hypothesized that the nutrient-dependent downregulation of LSPs may help preserve organismal growth by increasing the availability of amino acids for immediate utilization. To test this hypothesis, we further reduced *lsp1* expression using fat body-specific RNAi in larvae reared on LPD. Remarkably, *lsp1* knockdown largely reversed the reduction in adult body size associated with low-protein nutrition (Fig. 2C). Comparable effects were observed following knockdown of *lsp2* alone or combined knockdown of *lsp1* and *lsp2* in larvae reared on LPD (Figs. S2A, S2B). Notably, despite the limited availability of dietary protein, *lsp1*-deficient larvae developed into adults larger than control flies reared on a normal diet. Together, these findings demonstrate that reducing LSP levels mitigates the growth-restrictive effects of low-protein nutrition and suggest that the nutrient-dependent regulation of LSP abundance may represent a physiological mechanism that helps sustain growth under nutrient-limiting conditions.

We next investigated whether reducing LSP1 expression promotes larval survival under conditions of complete nutrient deprivation. At 96 h AEL, larvae were transferred to 1% agar medium, and the proportion of larvae progressing to pupariation was quantified. Only approximately 30% of control larvae subjected to nutrient deprivation reached the pupal stage. All pupae subsequently developed into adults, indicating that mortality was restricted to the larval stage. Fat body-specific *lsp1* knockdown markedly increased the proportion of larvae surviving to pupariation under nutrient-deprived conditions (Fig. 2D). These findings suggest that reducing LSP1 expression mitigates the adverse effects of nutrient deprivation during larval development on survival and final body size.

To further investigate the physiological significance of starvation-induced LSP1 downregulation, we examined whether elevating LSP1 expression compromises survival during nutrient deprivation. Using the *r4-QF2* driver (Riabinina & Potter, 2016), we overexpressed *lsp1α* specifically in the larval fat body and subjected larvae to complete nutrient deprivation at 96 h AEL. Interestingly, fat body-specific *lsp1α* overexpression resulted in an approximately fivefold increase in *lsp1α* transcript levels, accompanied by substantial increases in the transcript levels of *lsp1β*, *lsp1γ* and *lsp2* (Fig. S2C). Together with the coordinated reduction in *lsp* transcript levels observed following *lsp1* knockdown (Fig. S1B), these findings further support the possibility of a complex regulation of LSP expression. Thus, overexpression of a single LSP1 subunit may enhance the abundance of both LSP1 and LSP2 storage protein complexes. Approximately 60% of control larvae subjected to nutrient deprivation reached the pupal stage, with no subsequent mortality during metamorphosis. In contrast to the effects of *lsp1* knockdown, fat body-specific *lsp1α* overexpression substantially reduced the proportion of nutrient-deprived larvae surviving to pupariation (Fig. 2E). Together, these reciprocal genetic manipulations support the notion that starvation-induced downregulation of LSP1 expression represents an adaptive response that promotes survival and helps sustain developmental growth under nutrient-limiting conditions, potentially by adjusting the allocation of amino acids between storage and immediate physiological requirements.

### LSP1 mediated effects on growth are dependent on TOR signalling

LSPs are synthesized in large quantities by the fat body during the third-instar larval stage, a period of rapid organismal growth, and serve as amino acid reserves for subsequent utilization during metamorphosis and early adulthood (Kosakamoto et al., 2026; Valzania et al., 2024; J.-A. Lepesant et al., 1986; Powell et al., 1984; Sato & Roberts, 1983). Recent findings demonstrating that amino acid allocation to hexamerin stores constrains the growth of early-developing organs further highlight the importance of balancing nutrient storage with the immediate demands of developmental growth (Valzania et al., 2024). Based on the increased adult body size and weight observed following LSP1 depletion, we hypothesized that amino acids that would otherwise be incorporated into LSP1 may become available for immediate utilization, thereby promoting developmental growth. The Target of Rapamycin complex 1 (TORC1) couples cellular amino acid availability to anabolic processes, including protein synthesis, and thereby regulates cellular growth and organismal development (Layalle et al., 2008; E. Kim et al., 2008). Furthermore, amino acid sensing through TORC1 in the larval fat body regulates systemic insulin signalling by modulating the secretion of Drosophila insulin-like peptides (Géminard et al., 2009; Colombani et al., 2003). We therefore investigated whether reducing LSP1 expression enhances TORC1 and insulin signalling during larval development, potentially accounting for the increased organismal growth observed upon LSP1 depletion.

To determine whether TORC1 activity is required for the growth-promoting effects of LSP1 depletion, we treated larvae with rapamycin, which forms a complex with FKBP12 to inhibit TORC1 activity (Potter et al., 2019; Guertin & Sabatini, 2009; Wullschleger et al., 2006). Since LSP1 expression and accumulation occur predominantly during the third-instar larval stage, larvae were treated with 100 µM rapamycin from the onset of the third instar (80 h AEL) to minimize potential effects on earlier developmental stages. Rapamycin treatment significantly suppressed the increase in adult body weight associated with *lsp1* knockdown (Fig. 3A), while having only a marginal effect on the body weight of control flies. These observations suggest that TORC1 activity is required for the enhanced growth resulting from LSP1 depletion. To further establish the contribution of TORC1 to this growth phenotype, we genetically attenuated TORC1 activity by knocking down *Raptor* (regulatory associated protein of mTOR), an essential component of TORC1, specifically in the fat body (Hara et al., 2002; D.-H. Kim et al., 2002). Fat body-specific *Raptor* knockdown attenuated the growth-promoting effect of LSP1 depletion (Fig. 3B), providing further evidence for the contribution of fat body TORC1 activity to the observed increase in organismal growth.

**Figure 3:**
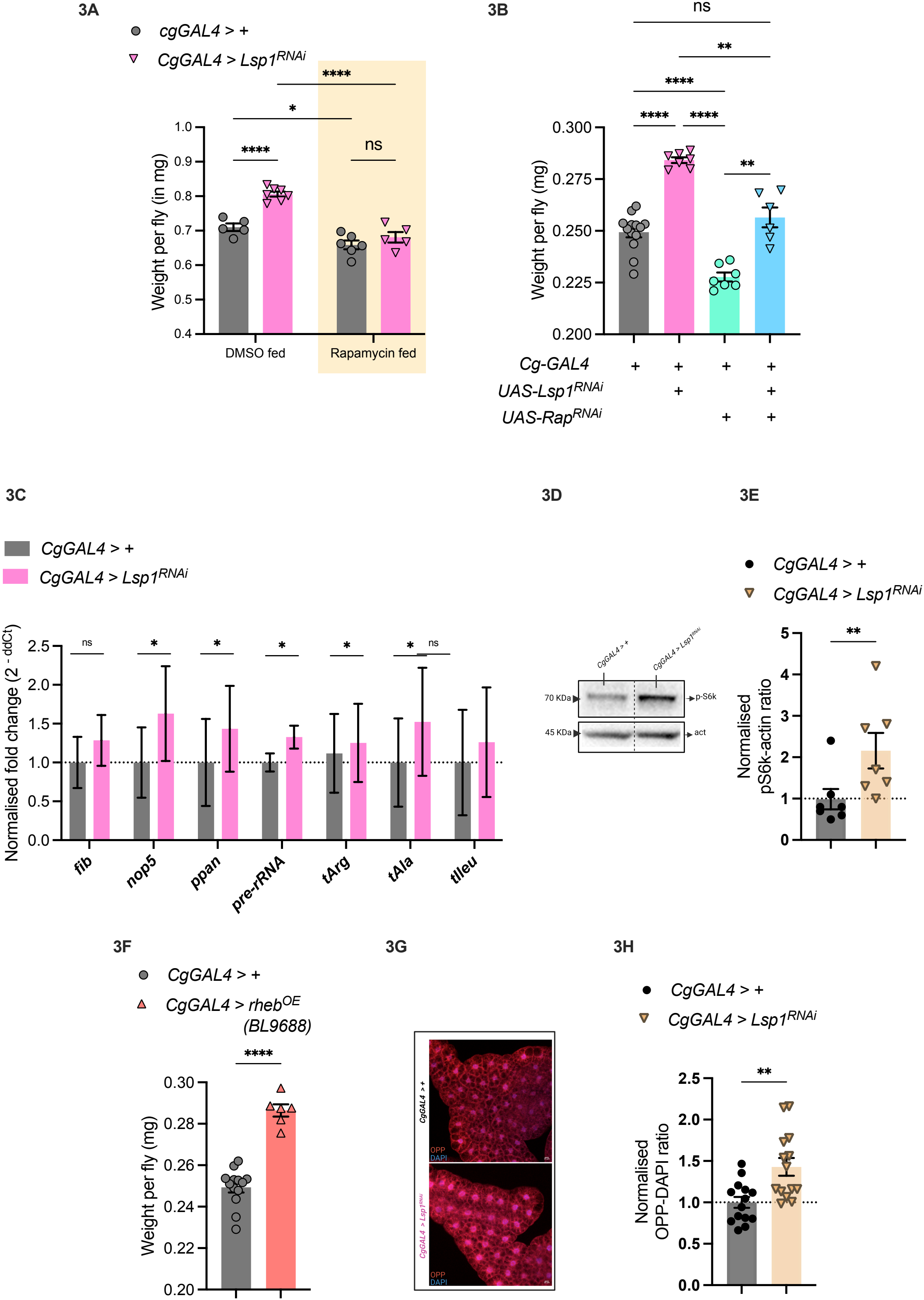
LSP1-mediated effects on growth are dependent on TOR signalling. **A.** Body weight per fly (in mg) of flies emerging from larvae exposed to 500μM rapamycin solution at 80h after egg laying till end of development. DMSO-fed controls were also recorded for their weights [n ≥ 5, each data point is the average weight of independent groups of 30 flies weighed] **B.** Body weight per fly (in mg) of control, *Lsp1* knockdown, *Raptor* knockdown and combined knockdown of both specifically in fat body [n ≥ 6, each data point is the average weight of independent groups of 30 flies weighed] **C.** Transcript abundance represented as fold change (2^-ddCt^ values) with respect to *act5C* (grey bars) as house keeping control of *fib, nop5, ppan, pre-rRNA, tRNA-Arg, tRNA-Ala* and *tRNA-Ileu* transcript levels measured in control versus *Lsp1* knockdown larvae (pink bars) normalised to control average [n ≥ 4] **D - E.** Representative immunoblot image of phospho-s6k and actin of control versus Lsp1 knockdown larvae and the same quantified across biological replicates. [n = 7, p=0.0099] **F.** Body weight per fly (in mg) of adipose-specific *rheb*-overexpressed larvae (orange bars) [n ≥ 6, each data point is the average weight of independent groups of 30 flies weighed, p<0.0001] **G.** Representative confocal micrographs showing O-propargyl-puromycin (OPP) incorporation in the fat body of control and *Lsp1* knockdown third-instar larvae as an indicator of nascent polypeptide synthesis. **H.** Quantification of OPP fluorescence intensity to DAPI intensity ratios (yellow bars) normalised to control average. [n = 14, p=0.0026]. All data is represented as average with error bars showing SEM. ***Fig 3A** was analysed using Two-Way ANOVA followed by Tukey’s HSD post-hoc test for multiple comparisons. **Fig 3B** was analysed using Brown-Forsythe and Welch ANOVA test followed by Dunnett’s T3 for multiple comparisons test. **Fig 3C** analysed using Paired t-test between ddCt values of controls and experimentals for every gene. **Fig 3E** was analysed using Mann-Whitney test **Fig 3H** was analysed using Welch’s t-test. Statistically significant differences are designated based on p-values, as * if p <0.05, ** if p< 0.01,**** if p < 0.0001 and ns if not significantly different*.

Having established a contribution of TORC1 activity to the growth-promoting effects of LSP1 depletion, we next examined whether reducing LSP1 expression enhances TOR signalling during larval development. We first quantified the expression of genes involved in ribosome biogenesis and RNA components of the translational machinery, whose abundance is regulated by nutrient-dependent TOR signalling (Marshall et al., 2012; Li et al., 2010; Grewal et al., 2007). LSP1 depletion increased the transcript levels of the ribosome biogenesis-associated genes *nop5* and *ppan*, as well as the levels of *pre-rRNA*, *tRNA-Arg* and *tRNA-Ala*, consistent with elevated TOR pathway activity (Fig. 3C). In agreement with these transcriptional changes, phosphorylation of S6 kinase (pS6K), a well-established biochemical readout of TORC1 activity (Gao et al., 2002; Zhang et al., 2000), was increased following LSP1 depletion (Figs. 3D, E). Consistent with a growth-restrictive role for larval amino acid storage, Valzania et al. (2024) previously reported increased S6K phosphorylation and enhanced growth in wing imaginal discs following the depletion of larval hexamerin stores. Our observations extend these findings by implicating TORC1 activity in the enhanced organismal growth associated with LSP1 depletion.

To determine whether enhanced TORC1 activity in the larval fat body is sufficient to promote systemic growth, we overexpressed *Rheb* (ras homolog enriched in brain), a small GTPase that activates TORC1 (Patel et al., 2003; Saucedo et al., 2003; Stocker et al., 2003). Fat body-specific *Rheb* overexpression increased adult body size, phenocopying the growth-promoting effect of LSP1 depletion (Fig. 3F). As TORC1 promotes cellular growth in part by enhancing ribosome biogenesis and protein synthesis (Teleman et al., 2008; Wullschleger et al., 2006), we next examined whether LSP1 depletion influences protein synthesis in the larval fat body using an O-propargyl-puromycin (OPP) incorporation assay (Valzania et al., 2026; Kiparaki & Baker, 2023). OPP incorporation was significantly elevated in the fat body of *lsp1*-knockdown larvae, indicative of enhanced protein synthesis (Figs. 3G, H). Together, these findings identify TORC1 signalling as an important mediator of the growth-promoting effects of LSP1 depletion. We propose that, during larval development, the extent of amino acid allocation to storage proteins influences the availability of resources for immediate anabolic utilization, thereby modulating nutrient-sensitive growth pathways and ultimately determining organismal size.

### LSP1 regulates insulin signaling during larval stages

In *Drosophila*, developmental growth is largely regulated by insulin signalling, which is activated by several *Drosophila* insulin-like peptides (DILPs), including DILP2, DILP3 and DILP5, produced by insulin-producing cells (IPCs) in the brain (Nässel et al., 2013; Géminard et al., 2009; Zhang et al., 2009; Ikeya et al., 2002). The larval fat body functions as a major nutrient-sensing organ and communicates nutrient availability to the IPCs through various humoral signals that regulate DILP production and secretion (Delanoue et al., 2016; Koyama & Mirth, 2016; Sano, 2016; Géminard et al., 2009; Colombani et al., 2003). Given the enhanced TORC1 activity observed following LSP1 depletion, we investigated whether reducing LSP1 expression in the fat body also influences systemic insulin signalling. We first quantified the transcript levels of *dilp2*, *dilp3* and *dilp5* in late third-instar larvae. LSP1 depletion markedly increased the transcript levels of all three *dilp* genes, suggesting an enhanced capacity for DILP production (Fig. 4A). Furthermore, immunostaining revealed reduced DILP2 accumulation in the IPCs of *lsp1*-knockdown larvae, consistent with enhanced DILP2 release (Fig. 4B). Together, these observations suggest that reducing LSP1 expression in the larval fat body influences both *dilp* gene expression and DILP2 secretion, potentially enhancing systemic insulin signalling.

**Figure 4:**
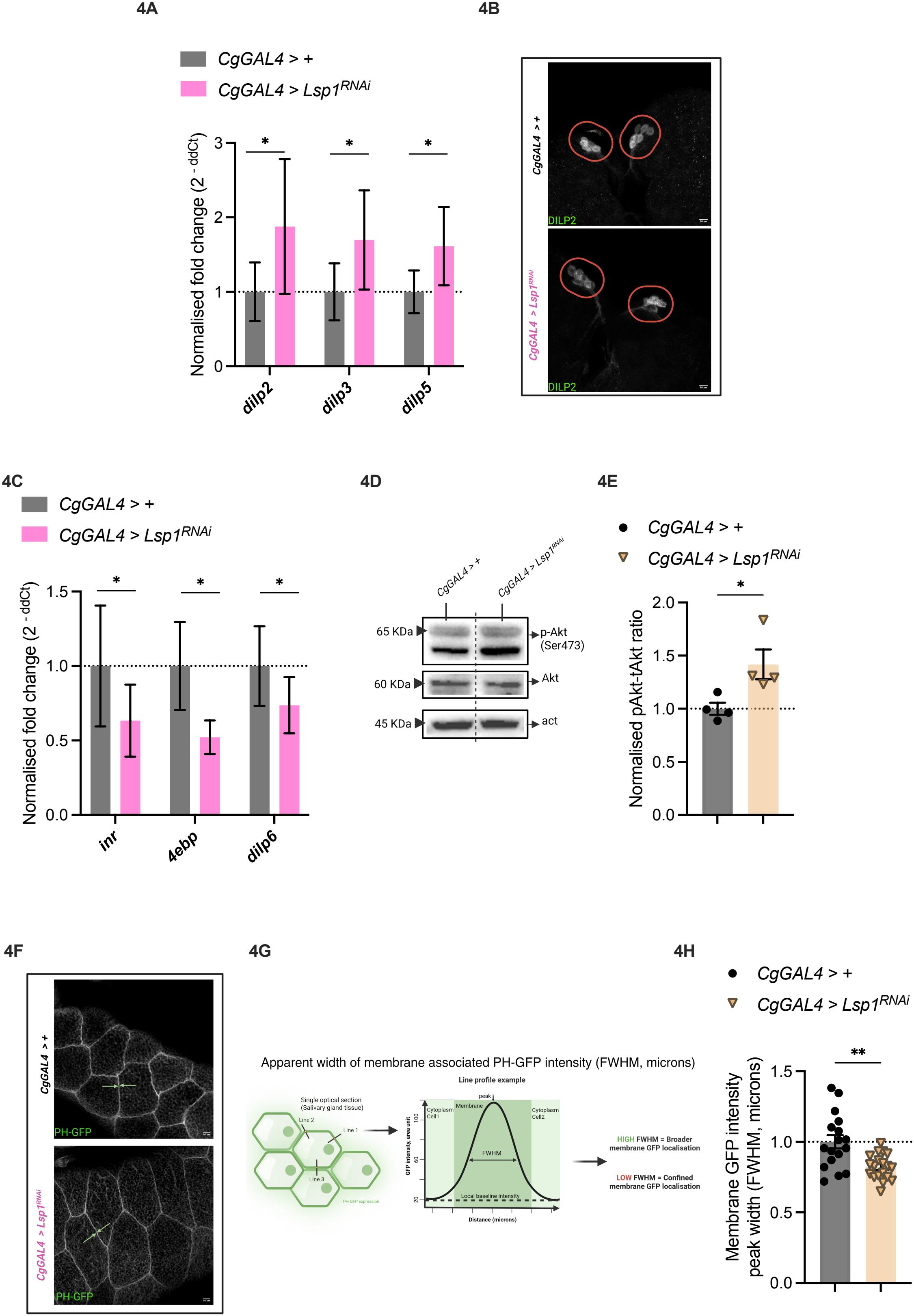
LSP1 regulates insulin signaling during larval stages. **A.** Transcript abundance represented as fold change (2^-ddCt^ values) with respect to *act5C* as house keeping control of *dilp2, dilp3* and *dilp5* measured in control (grey bars) versus *Lsp1* knockdown larvae (pink bars) normalised to control average [n ≥ 6] **B.** Representative confocal micrographs (greyscale) of DILP2 levels (red circles) in insulin-producing cells in larval brains. **C.** Transcript abundance represented as fold change (2^-ddCt^) with respect to *act5c* as housekeeping control of InS peripheral target genes *inr, 4ebp* and *dilp6* transcript levels measured in control versus *Lsp1* knockdown larvae (pink bars) normalised to control average [n ≥ 4] **D-E.** Representative immunoblot image of phospho-Akt, total Akt and actin of control versus *Lsp1* knockdown third-instar larvae and quantification of the ratio of relative abundance of phospho-Akt and total Akt (yellow bar) across biological replicates. [n = 4, p=0.0286] **F.** Representative confocal micrographs (greyscale) showing PH-GFP in-vivo reporter (green arrows) probed in the salivary gland tissue of late 3rd instar larvae as a peripheral insulin signaling readout. **G.** Schematic representation of membrane GFP intensity peak width measurement by full width-half maxima (FWHM) )method (created with *BioRender.com*). **H.** Quantification of GFP fluorescence intensity (FWHM peak widths) of 3rd instar Lsp1^RNAi^ knockdown larvae (yellow bar) normalised to control average [n_control_=17 and n_Lsp1RNAi_=19, p=0.0021]. All data is represented as average with error bars showing SEM. ***Figs 4A** and **4C** were analysed using Paired t-test between ddCt values of controls and experimentals for every gene. **Fig 4E** was analysed using Mann Whitney test. **Fig 4H** was analysed using Welch’s t-test. Statistically significant differences are designated based on p-values, as * if p <0.05, ** if p< 0.01,**** if p < 0.0001 and ns if not significantly different*.

To determine whether these changes in DILP expression and accumulation were accompanied by enhanced insulin pathway activity, we examined the expression of established insulin-responsive genes. The expression of several dFOXO-responsive genes, including *4ebp* (eIF4E-binding protein), *InR* (insulin receptor) and *dilp6* (*Drosophila* insulin-like peptide 6), is negatively regulated by insulin signalling (Bai et al., 2012; Puig & Tjian, 2005; Puig et al., 2003). Fat body-specific *lsp1* knockdown reduced the transcript levels of all three genes in late third-instar larvae, consistent with enhanced insulin pathway activity (Fig. 4C). In agreement with these transcriptional changes, the abundance of phosphorylated Akt (pAkt), a biochemical readout of insulin pathway activity (Alessi et al., 1996), was elevated in *lsp1*-knockdown larvae (Fig. 4D). We next assessed PI3K signalling using the tGPH reporter, which comprises GFP fused to the pleckstrin homology (PH) domain of GRP1 downstream of tubulin promoter and is recruited to the plasma membrane upon accumulation of phosphatidylinositol (3,4,5)-trisphosphate (PIP3) (Britton et al., 2002). Analysis of fluorescence intensity profiles across the plasma membrane of larval salivary gland cells revealed a reduction in the full width at half maximum (FWHM) (Jiang et al., 2018) of the membrane-associated GFP intensity peak following *lsp1* knockdown (Figs. 4F–H). This narrower fluorescence intensity profile is consistent with greater spatial confinement of the reporter to the plasma membrane, providing further support for enhanced PI3K signalling in peripheral tissues. Collectively, these findings demonstrate that fat body-specific LSP1 depletion is associated with enhanced systemic insulin signalling, in addition to elevated TORC1 activity and protein synthesis, suggesting that LSP abundance influences multiple nutrient-sensitive pathways that regulate developmental growth.

### LSP1 regulates adult physiology and metabolic homeostasis

The larval fat body plays an important role in shaping adult physiology by accumulating nutrient reserves that support the metabolic demands of metamorphosis and early adulthood (Valzania et al., 2024; Rehman & Varghese, 2021; Aguila et al., 2007). At the onset of metamorphosis, the larval fat body dissociates into individual adipocytes that persist into early adulthood, providing nutrient reserves that support newly emerged flies (Aguila et al., 2007; Nelliot et al., 2006). This persistence of larval adipocytes, together with the reuptake of circulating LSPs by the fat body during metamorphosis, raises the possibility that larval LSP reserves are carried over into adulthood. Although LSPs are predominantly synthesized during larval development, expression of LSP2 in adult adipose tissue has long been recognized (Beneš et al., 1990). Subsequent proteomic analyses revealed that both LSP1 and LSP2 persist into early adulthood, with their abundance declining concomitantly with a transient surge in protein translation and fat body remodelling, whereas translational inhibition sustains their levels (Kim et al., 2023). More recent studies have demonstrated the presence and roles of both LSP1 and LSP2 in adult flies (Kosakamoto et al., 2026; Wang et al., 2026; Zike et al., 2026). In particular, Kosakamoto et al. (2026) identified LSP2 as a molecular mediator of nutritional memory, linking larval protein availability to adult translational capacity and lifespan. Together, these observations prompted us to investigate whether reducing LSP1 expression in the fat body influences adult metabolic homeostasis and physiology.

As described in the earlier section, reducing LSP1 expression in the fat body increased adult triglyceride stores and conferred enhanced resistance to prolonged nutrient deprivation in male flies (Figs. 1A, B and S5A, A′, B, B′). Despite progressive depletion of triglycerides during starvation, these flies maintained higher lipid reserves than controls throughout the period examined (Fig. 1D). Notably, the increased body weight of *lsp1*-knockdown flies persisted even after 24 h of starvation (Fig. S5C), suggesting that the weight difference could not be attributed solely to increased gut contents and to the excess lipid stores. LSP1 depletion also increased whole-body glycogen stores, indicating that its metabolic consequences extend beyond lipid accumulation to carbohydrate storage (Fig. 5A). Previous studies have demonstrated that nutrient availability during larval development can have lasting effects on adult energy reserves, metabolic regulation and starvation resistance (Kosakamoto et al., 2026; Makwisa et al., 2025; Rehman & Varghese, 2021). Interestingly, LSP1-deficient male flies exhibited pronounced hyperphagia, with approximately threefold higher food intake under fed conditions and 1.5-fold higher intake following starvation compared with controls (Fig. 5B). Remarkably, food intake in fed *lsp1*-knockdown flies exceeded even that of control flies subjected to 12 h of starvation. This increased feeding behaviour may reflect altered nutrient sensing or changes in inter-organ signalling that couples peripheral nutrient availability to feeding behaviour (Kosakamoto et al., 2026; Sun et al., 2017). Collectively, these observations suggest that LSP1 depletion alters the regulation of nutrient acquisition and energy storage during adulthood, potentially contributing to enhanced starvation resistance. The coexistence of hyperphagia and elevated lipid and glycogen reserves raises the possibility that reduced amino acid storage capacity alters nutrient sensing independently of the abundance of energy reserves. Given the recently established roles of LSPs in linking developmental nutrition to adult anabolic activity, these findings further suggest that amino acid storage proteins may contribute to the coordination of nutrient-homeostasis with overall energy balance during adulthood.

**Figure 5:**
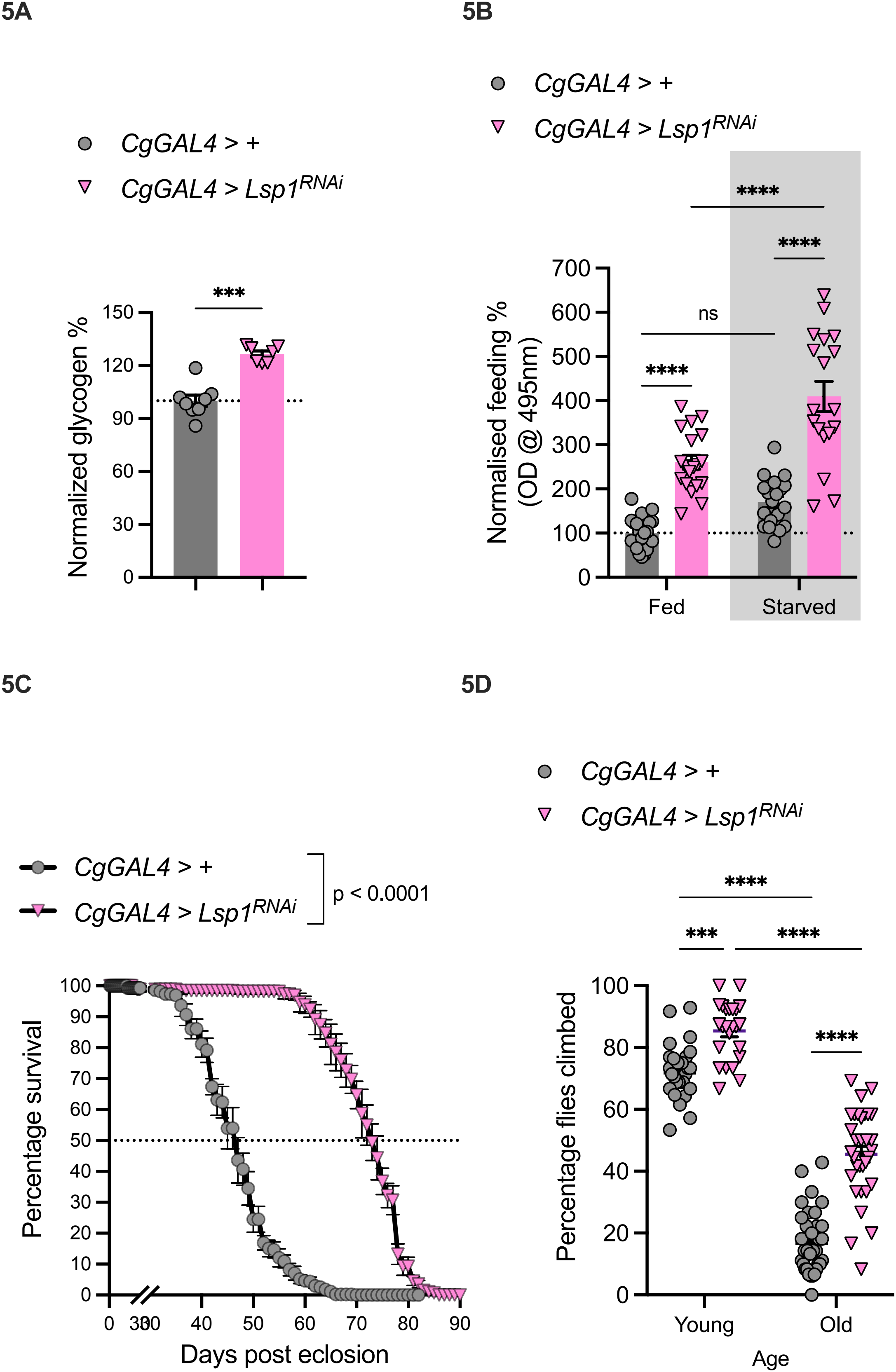
LSP1 regulates adult physiology and metabolic homeostasis. **A.** Glycogen levels of control and *Lsp1* knockdown flies normalized to average of controls (in percentage). [n = 8 for both genotypes, p = 0.0003]. **B.** OD values of *ad-libitum* fed flies and 12h-starved flies (grey background) subjected to 30min OrangeG feeding for hunger response measurements, normalised to control average OD [n ≥ 18] **C.** Longevity plot of control and *Lsp1* knockdown flies plotted as percentage vs days post eclosion [n = 6, N = 376 control flies and 275 *Lsp1* knockdown flies] **D.** Climbing ability measured as a proxy for neurodegeneration compared between young (day5) and old (day30) age plotted as percentage flies that climbed 5cm in 3 seconds [n ≥ 24, at least 240 flies were tested per genotypes]. All data is represented as average with error bars showing SEM. ***Fig 5A** was analysed using Mann Whitney test **Fig 5B** and **5D** was analysed using Two-Way ANOVA followed by Tukey’s HSD post-hoc test for multiple comparisons. **Fig 5C** was assessed using log-rank analysis. Statistically significant differences are designated based on p-values, as * if p <0.05, ** if p< 0.01,**** if p < 0.0001 and ns if not significantly different*.

Recent studies have identified important roles for larval serum proteins in the regulation of adult fitness and longevity in *Drosophila* (Kosakamoto et al., 2026; Wang et al., 2026; Zike et al., 2026; Valzania et al., 2024). While depletion of hexamerin reserves during larval development has been reported to compromise adult fitness and shorten lifespan (Valzania et al., 2024), recent studies have demonstrated that reducing LSP abundance can also promote longevity, depending on the developmental and physiological context (Kosakamoto et al., 2026; Wang et al., 2026; Zike et al., 2026). Given the altered metabolic physiology of LSP1-deficient flies, we next investigated whether reducing LSP1 expression influences adult lifespan. Interestingly, *lsp1* knockdown substantially extended the lifespan of male flies compared with controls (Fig. 5C). A similar extension of lifespan was observed following combined knockdown of *lsp1* and *lsp2* (Figs. S5D, E). To determine whether the increased longevity was accompanied by better maintenance of physiological function during aging, we assessed locomotor performance using a negative geotaxis assay (Madabattula et al., 2015). At 30 days of age, *lsp1*-knockdown males exhibited markedly better climbing performance than age-matched controls (Fig. 5D). Although a moderate improvement in climbing performance was also evident in eight-day-old *lsp1*-knockdown flies, the difference was more pronounced in older flies. Interestingly, enhanced climbing performance was also observed following *lsp2* knockdown or combined knockdown of *lsp1* and *lsp2*, but was evident only in older flies (Figs. S5D′, E′). These observations indicate that LSP1 depletion improves locomotor performance in older flies, suggesting a beneficial effect on the maintenance of physiological function during aging.

Together, these findings demonstrate that LSP1 depletion has widespread consequences for adult physiology, encompassing feeding behaviour, energy storage, starvation resistance, lifespan and locomotor performance. Notably, lifespan extension in LSP1-deficient males was accompanied by increased food intake, elevated energy reserves and improved locomotor performance at older ages. These observations suggest that the regulation of amino acid storage may influence adult longevity and physiological function in ways that are not readily explained by changes in food intake or energy reserves alone.

### LSP1 deficiency reduces TOR signalling but does not affect insulin signalling in adult flies

We hypothesised that the extended lifespan of LSP1-deficient male flies may arise from altered amino acid homeostasis during adulthood, resulting from diminished larval-derived LSP1 reserves and/or reduced LSP1 synthesis in the adult fat body. Dietary protein and amino acid restriction have been shown to promote longevity in *Drosophila* (Min & Tatar, 2006) . Furthermore, recent findings demonstrate that reducing developmentally accumulated LSP2 reserves extends adult lifespan, highlighting the importance of internal amino acid reserves in regulating longevity (Kosakamoto et al., 2026). We therefore investigated whether increasing dietary protein availability could attenuate the lifespan extension associated with LSP1 depletion by supplementing the adult diet with twofold (2×) or fourfold (4×) the standard yeast concentration. While the 2× yeast diet modestly attenuated the lifespan extension of *lsp1*-knockdown flies (Fig. S6A), a slightly better attenuation was observed with the 4× yeast diet (Fig. 6A). These observations suggest that the longevity-promoting effects of LSP1 depletion are modulated by dietary nutrient availability, supporting a potential contribution of altered amino acid homeostasis to the observed lifespan phenotype.

**Figure 6.**
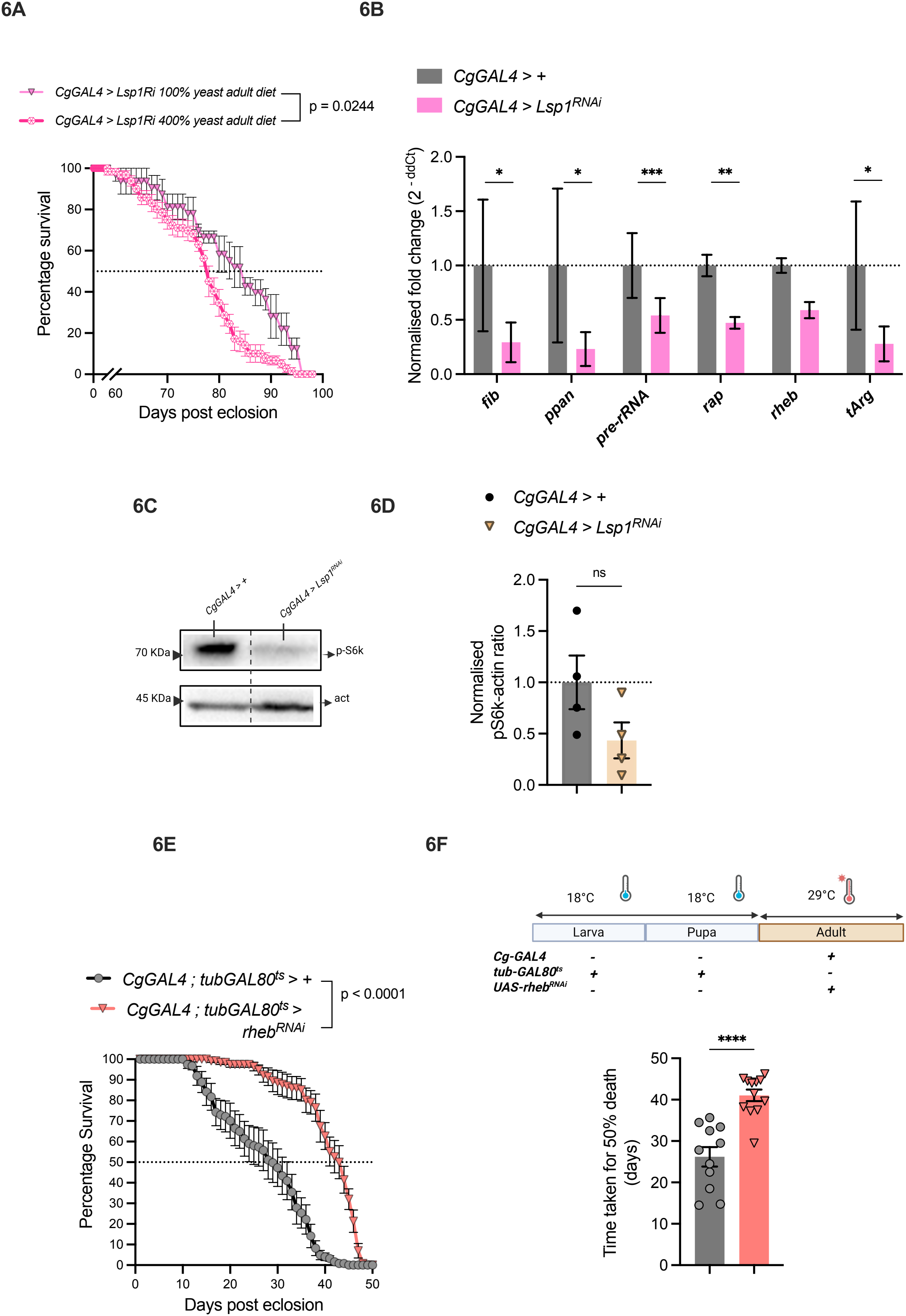
LSP1 deficiency reduces TOR signalling but does not affect insulin signalling in adult flies. **A.** Longevity plot of control and *Lsp1* knockdown flies reared on normal food (100%) versus flies reared on 4X times yeast content (400%) [n ≥ 4, 95 control flies and 104 *Lsp1* knockdown flies were fed on 4X Yeast diet while ample control and *Lsp1* knockdown flies were also maintained parallelly in 1X Yeast as internal controls] **B.** Transcript abundance represented as fold change (2^-ddCt^ values) with respect to *rp49 as the housekeeping control* of *fib, ppan, pre-rRNA, tRNA-Arg, rap* and *rheb* transcript levels (pink bars) measured in control and *Lsp1* knockdown adults normalised to control average [n ≥ 3] **C and D.** Representative immunoblot image of phospho-s6k and actin of control versus *Lsp1* knockdown adults and the same quantified (yelow bar) across biological replicates. [n = 4, p=0.1285] **E and F.** Lifespan plot of flies where *rheb* knockdown was driven specifically in fat body post eclosion (temperature exposure schematic created with *BioRender.com*), throughout adulthood and time (in days) at 50% death [n_control_=12, 107 flies and n_rhebRNAi_=11, 122 flies] and 50% death (in days) plotted for both genotypes (grey and orange bars). All data is represented as average with error bars showing SEM. ***Figs 6A** and **E** were assessed using log-rank analysis. **Fig 6B** was analysed using Paired t-test between ddCt values of controls and experimentals for every gene. **Figs 6D** and **F** were analysed using Welch’s t-test. Statistically significant differences are designated based on p-values, as * if p <0.05, ** if p< 0.01,**** if p < 0.0001 and ns if not significantly different*.

As LSPs are predominantly synthesised during larval development and subsequently reabsorbed by the fat body at the larval-to-pupal transition, reducing their expression may influence the abundance of amino acid reserves carried over into adulthood (Kosakamoto et al., 2026; Valzania et al., 2024). In addition, fat body-specific *lsp1* knockdown may reduce LSP1 synthesis during adulthood. These could potentially influence nutrient-responsive pathways, including insulin/IGF-like signalling (IIS) and TOR signalling. Attenuation of these pathways has been shown to extend lifespan in *Drosophila* and several other model organisms, highlighting their evolutionarily conserved roles in the regulation of longevity (Giannakou & Partridge, 2007; Kapahi et al., 2004). To investigate whether LSP1 depletion affects insulin signalling (cited earlier) during adulthood, we quantified the expression of *dilp* genes and downstream insulin-responsive genes in five-day-old male flies. Although the transcript levels of *dilp2*, *dilp3* and *dilp5* were reduced following LSP1 depletion (Fig. S6B), the expression of downstream insulin-responsive genes showed only a non-significant trend towards increased expression (Fig. S6C). Furthermore, the abundance of phosphorylated Akt (pAkt) was not significantly altered in LSP1-deficient flies (Figs. S6D, E). Thus, unlike our observations during larval development, LSP1 depletion did not elicit a consistent change in downstream insulin pathway activity during adulthood. These findings suggest that substantial attenuation of systemic insulin signalling may not be responsible for the longevity phenotype associated with LSP1 depletion. Interestingly, recent studies examining the longevity-promoting effects of LSP2 depletion have also reported no significant alteration in Akt phosphorylation or downstream insulin pathway activity (Kosakamoto et al., 2026; Wang et al., 2026), suggesting that the effects of LSP depletion on adult longevity may be more closely associated with alterations in TOR signalling than with substantial attenuation of systemic insulin signalling.

We next investigated whether LSP1 depletion influences TORC1 signalling during adulthood. The expression of TOR-responsive genes was reduced in adult males following fat body-specific *lsp1* knockdown, consistent with attenuated TOR pathway activity (Fig. 6B). In agreement with these transcriptional changes, the abundance of phosphorylated S6K (pS6K) was also reduced in LSP1-deficient flies (Figs. 6C, D). These observations contrast with the enhanced TORC1 activity observed following LSP1 depletion during larval development, suggesting that the influence of LSP1 on nutrient-sensitive anabolic signalling differs across developmental stages. Consistent with our observations in adult flies, recent studies have identified roles for adipocyte-derived LSPs in promoting TOR signalling during adulthood (Wang et al., 2026; Zike et al., 2026). Furthermore, depletion of LSP2 has been shown to attenuate adult translational activity and extend lifespan (Kosakamoto et al., 2026; Wang et al., 2026). To investigate whether attenuation of TORC1 activity during adulthood could contribute to enhanced longevity, we knocked down *Rheb*, a positive regulator of TORC1, specifically during adulthood. Adult-specific *Rheb* knockdown extended lifespan, phenocopying the longevity-promoting effect of LSP1 depletion (Figs. 6E, F). Together, these observations suggest that reduced TORC1 activity during adulthood may contribute to the increased longevity of LSP1-deficient flies. Collectively, these findings associate the extended lifespan of LSP1-deficient male flies with attenuated TORC1 signalling during adulthood. In contrast to the growth-promoting effects of enhanced TORC1 activity following LSP1 depletion during larval development, reduced TORC1 activity during adulthood may favour longevity.

We propose that the physiological consequences of altering amino acid storage capacity depend on the life stage, with LSP1 accumulation potentially constraining growth during larval stages, while larval LSP1 reserves and/or adult-derived LSP1 contribute to the maintenance of adult metabolic homeostasis and normal ageing.

## DISCUSSION

Balancing nutrient storage with immediate physiological requirements is fundamental to metabolic homeostasis, particularly in organisms that experience fluctuations in nutrient availability and transitions between feeding and non-feeding developmental stages. Our study identifies the regulation of larval serum protein 1 (LSP1) abundance as an important component of this balance in *Drosophila*. Reducing LSP1 expression enhanced developmental growth, accompanied by increased TORC1 and insulin signalling and protein synthesis. In contrast, LSP1 depletion was associated with attenuated TORC1 activity and extended lifespan in adult males, alongside increased energy reserves and starvation resistance. Furthermore, our findings suggest that nutrient deprivation-induced downregulation of LSP1 expression facilitates larval survival and helps preserve final adult body size. Together, these observations highlight the importance of regulating amino acid storage according to changing nutritional and physiological requirements across life stages.

LSPs have traditionally been viewed as amino acid reserves that support tissue formation during metamorphosis and physiological requirements during early adulthood. However, their accumulation during rapid larval growth represents a substantial metabolic investment, potentially limiting resources available for immediate growth. Valzania et al. (2024) demonstrated that preventing hexamerin accumulation enhances the growth of early-developing organs at the expense of late-forming structures, altering adult body allometry. Our observations further support the notion that amino acid allocation to storage proteins can constrain developmental growth.

The reduction in *lsp* transcript levels following nutrient deprivation is consistent with previous observations of reduced circulating LSP abundance in starved larvae (Handke et al., 2013). Our findings extend these observations by providing functional evidence for the physiological significance of LSP1 downregulation. Reducing LSP1 expression mitigated the growth-restrictive effects of a low-protein diet and enhanced survival during complete nutrient deprivation, whereas LSP1 overexpression compromised survival. These reciprocal effects suggest that limiting amino acid allocation to storage proteins during nutrient scarcity may favour immediate physiological requirements, and may also contribute to enhanced survival. Our observations are also consistent with recent findings that *Drosophila* populations evolutionarily adapted to chronic larval malnutrition reduce their investment in systemic amino acid storage, potentially favouring immediate developmental requirements and improving pupation success (Senior et al., 2026). Together, these reports suggest that regulating amino acid allocation between storage and immediate utilisation constitutes an important component of both physiological and evolutionary adaptation to nutrient-limiting environments.

Our pharmacological and genetic experiments identify TORC1 signalling as an important contributor to the growth-promoting effects of LSP1 depletion. Elevated TORC1 activity and enhanced protein synthesis following LSP1 reduction may result from reduced sequestration of amino acids into storage proteins, increasing their availability for growth-associated biosynthesis. Valzania et al. (2024) reported enhanced TORC1 activity in wing imaginal discs following combined LSP1 and LSP2 depletion, without a corresponding increase in Akt phosphorylation or fat body TORC1 activity. Our findings extend these observations by implicating fat body TORC1 activity in enhanced organismal growth and revealing increased protein synthesis in the fat body and enhanced systemic insulin signalling. Given that TOR-dependent nutrient sensing in the larval fat body regulates DILP secretion through humoral signals (Colombani et al., 2003; Delanoue et al., 2016; Géminard et al., 2009; Koyama & Mirth, 2016), altered amino acid allocation following LSP1 depletion may influence the endocrine regulation of systemic growth.

Interestingly, TOR signalling promotes both hexamerin synthesis and systemic growth (Valzania et al., 2024), raising the possibility of a reciprocal regulatory relationship whereby LSP accumulation influences the resources available for TOR-dependent growth. The importance of hexamerins in determining growth outcomes is further illustrated by the ability of *Drosophila* tumours to exploit circulating LSPs to sustain tumour growth and prolong the developmental growth period through Dilp8 signalling (Valzania et al., 2026). These observations highlight how both the accumulation and utilisation of amino acid reserves can influence growth in physiological and pathological contexts.

The persistence of larval adipocytes into early adulthood (Aguila et al., 2007; Nelliot et al., 2006), together with adult LSP expression, suggests that both developmentally accumulated and newly synthesised LSPs contribute to adult physiology. Indeed, isotope-tracing experiments demonstrate that larval-derived LSP2 persists into early adulthood and is gradually replaced by newly synthesised LSP2 (Kosakamoto et al., 2026). The coexistence of hyperphagia and elevated lipid and glycogen reserves in LSP1-deficient males raises the possibility that altered amino acid homeostasis influences feeding independently of energy reserves. Given that amino acid availability and fat body-derived endocrine signals influence feeding behaviour (Madan et al., 2024; Liu et al., 2017; Sun et al., 2017; Géminard et al., 2009) the increased food intake observed in LSP1-deficient flies may reflect altered nutrient sensing or impaired communication of systemic nutritional status to the brain, potentially contributing to increased energy storage and starvation resistance.. Notably, the enhanced starvation resistance, locomotor performance and longevity of LSP1-deficient males contrast with the compromised adult fitness reported by Valzania et al. (2024). Moreover, Wang et al. (2026) observed lifespan extension following LSP2 depletion without significant changes in starvation resistance or climbing performance. These differences highlight the context-dependent effects of LSP depletion on adult physiology.

A particularly interesting finding of our study is the contrasting effects of LSP1 depletion on TORC1 activity during larval development and adulthood. While LSP synthesis may compete with the immediate biosynthetic requirements of growing larvae, accumulated reserves and newly synthesised LSPs may sustain nutrient-responsive signalling during adulthood. Recent studies provide mechanistic insights into this relationship. Kosakamoto et al. (2026) identified LSP2 as a mediator of nutritional memory, linking larval protein availability to adult translational capacity and lifespan. Wang et al. (2026) demonstrated that LSP2 functions as a nutrient-responsive feedback activator of mTORC1, regulating 4E-BP-dependent TOP mRNA translation and longevity. Furthermore, adipocyte-derived LSPs sustain TOR signalling in ovarian germline stem cells, highlighting their importance in adult tissue homeostasis (Zike et al., 2026). Consistent with these findings, our data shows that LSP1 depletion attenuated adult TORC1 activity without significantly altering downstream insulin signalling. Partial attenuation of lifespan extension by increased dietary yeast and the longevity-promoting effects of adult-specific *Rheb* knockdown support a potential contribution of altered nutrient sensing and reduced TORC1 activity to enhanced longevity. However, LSP2 depletion reduces mTORC1 activity without substantially decreasing free amino acid concentrations (Wang et al., 2026), suggesting that LSPs may influence nutrient signalling beyond their function as amino acid reserves. Whether similar mechanisms operate for LSP1 and whether reduced TORC1 activity directly mediates the lifespan extension remain to be established.

Collectively, our findings support an expanded view of amino acid storage proteins as dynamically regulated components of metabolic homeostasis. By influencing nutrient allocation and nutrient-responsive signalling in a stage and nutrient-dependent manner, LSP1 may coordinate developmental growth, adaptation to nutrient scarcity, adult physiological homeostasis and longevity.

## MATERIALS AND METHODS

### Fly stocks and growth conditions

All the fly stocks were maintained on standard cornmeal medium containing 5.82% cornmeal, 5.08% dextrose, 2.36% yeast, 0.8% agar (w/v) with 10% tegosept in 100% ethanol added as a fungicide. For experiments, embryo collection cages were set up using apple juice-sucrose-agar plates, and the flies were provided with yeast paste to stimulate egg laying. Fifty first instar larvae were collected per food vial. Incubators (Percival Scientific, Perry, IA, USA) were set at 25°C temperature, 70 ± 5% humidity and 12:12 hour light dark (LD) cycle to maintain UAS-GAL4 genetic crosses and experimental flies unless mentioned otherwise.

Cg-GAL4 (BL#7011), and R4-QF2 (BL#66476) lines were obtained from BDSC, UAS-*lsp1beta^RNAi^* (#35583) was obtained from VDRC, qUAS-*lsp1alpha^OE^* line was a kind gift from Pierre Leopold, the PH-GFP reporter line (*alphaTub84B-GFP::PH(Grb1)* construct - BL#8164), UAS-*raptor^RNAi^* (VDRC#106491), UAS-*rheb* (BL#9688) and UAS-*rheb^RNAi^* (BL#33966) were a kind gift from Girish Ratnaparkhi and UAS-*dilp5lacZ* was a kind gift from Ernst Hafen and *w^1118^* and *tub-GAL80^t^*^s^ were a kind gift from Steve Cohen.

For food manipulation experiments three different types of media were used - the normal protein diet (100%), the high protein diet (200% or 400% yeast concentration), and the low protein diet (50% yeast concentration). The F1 progeny of crosses were sexed, males were collected and aged for five days before being used to carry out measurements unless specified otherwise. We determined sample sizes (n) using previous experimental data from our lab and performed multiple biological replicates to guarantee robust and reproducible results.

### Pupal size, fly size and fly weight measurements

Five day old flies were imaged using Zeiss SteREO Discovery.V20 scope at 16x magnification and images were captured using the Zen imaging software. The measurements of fly size (along the anterior-posterior axis) was done using the line tool in Fiji (ImageJ) software.

For fresh weight measurements, multiple sets (represented by each data point in graphs) of thirty (arbitrary number) five-day-old flies were weighed using Sartorius Cubis® Micro Balance. Average weight per fly was calculated for every measurement. For dry weight measurements, the five day old flies were left to dehydrate for 24 hours at 60°C and then grouped (sets of thirty flies) for weight measurements. Independent biological replicates of this experiment were measured.

### Larval starvation survival assay

Embryo collections were done in a four-hour window and synchronised larvae were obtained by collecting the freshly hatched larvae at 26 hours after egg laying (28h AEL). To assess the effect of nutrient deprivation on larval gene expressions, control 86h AEL larvae were subjected to starvation for 24h in 1% agar medium. Age-matched larvae maintained under standard feeding conditions served as controls. Following the treatment, larvae were flash frozen in liquid nitrogen and then processed for RNA isolation and qRT-PCR.

To assess survival under prolonged nutrient deprivation, control and experimental larvae were reared on standard food until 94h AEL. Subsequently, groups of twenty from each genotype were transferred to a vial containing starvation medium (1% agar and 10% nipagin). The time of transfer was designated as 0h of starvation. Following starvation, larval survival through pupation was monitored. The number of surviving larvae that pupated were recorded at 4-h intervals.

### Larval rapamycin feeding

Rapamycin treatment was performed to inhibit the target of rapamycin (TOR) signalling during larval development. A 100 μM rapamycin working solution was prepared by dissolving rapamycin in DMSO and further diluting in molecular biology grade water. Larvae were collected at 24h AEL and maintained under normal feeding conditions until 80h AEL, corresponding to the early third-instar stage. At this timepoint, larvae were exposed to rapamycin by surface-dosing, where 100 μL of the rapamycin working solution was added dropwise to the surface of the food in each vial containing 50 larvae. Vehicle control vials received 100 μL of the DMSO-water solution, while untreated control vials were also run alongside. Larvae were subsequently maintained under the respective treatment conditions for the remainder of the experiment. Growth outcomes of this treatment was assessed as adult fly weights. Data was analyzed with Two-way ANOVA.

### Adult starvation susceptibility assay

Five day old flies were flipped into vials containing 1% agar medium, with 15-16 flies in each vial with ample technical replicates. This media prevents desiccation stress while only causing chronic nutrient deprivation. The number of fly deaths was recorded at every two-hour interval until all the flies died. Survivorship graph was plotted with each point in the curve representing the percentage survival of the flies w.r.t hours post starvation. Statistics were performed on the time at 50% death (hours post starvation).

### Adult triglyceride, glycogen and protein content measurements

Per day multiple sets of five flies and such sets across days were homogenized using zirconium oxide beads in 1.5mL tubes with 0.05% tween-20 and placed in Bullet Blender Storm BBY24M from Next Advance. The homogenate was incubated at 70°C for 5 minutes to inactivate the enzymes followed by centrifugation at 14000 rpm for 3 minutes to settle the fly debris. Sigma serum triglyceride determination kit (#TR0100) was used to assess triacylglyceride (TAG) level and manufacturer’s instructions were followed. Protein estimation was also carried out for the same lysates using BioRad Quick StartTM Bradford 1x Dye reagent (#500-0205). Glycogen levels were estimated with the same lysate using Sigma glycogen assay kit (#MAK465). This was followed by colorimetric estimation using TECAN Infinite M200 pro-multimode plate reader in 96-well format. The absorption maximum of 540nm, 570nm and 595nm were used for triglyceride, glycogen and protein sample ODs, respectively. OD values of triglyceride samples relative to protein content per fly were calculated (to account for differences in size or biomass) and normalised to controls for comparing percentage variations. ODs of glycogen samples were also normalised to controls.

For triglyceride utilisation assays, five-day-old males (15 flies per vial) were transferred to vials containing 1% agar to starve them and the flash frozen at 12 hours (T_mid_) and 24 hours (T_late_) post start of starvation. The flies were then homogenised and ODs were measured as per the aforementioned protocol. For analysis, measurements were compared to the ODs of flies frozen at the 0th hour of starvation (T_0_).

### Ad-libitum and starvation-induced feeding assay

For ad-libitum feeding assay, five day old flies were flipped into vials containing 1% agar medium containing yeast paste with Orange G (Sigma) for 30 minutes and left undisturbed, with 15-16 flies in each vial with ample technical replicates. These flies are flash frozen at this point. For starvation-induced feeding responses, five day old flies were flipped into vials containing 1% agar medium for 12 hours to induce hunger, and then flipped for the Orange G feeding and frozen after 30 minutes as mentioned earlier. The flies were then homogenized using zirconium oxide beads in homogenization buffer (0.05% Sigma Tween-20) using the bullet blender, centrifuged at 12,000 rpm for 3 minutes and the supernatant was used for the colorimetric estimation at 478nm using a Spectramax plate reader in 96-well flat-bottom plates. The absorbance normalized against the control was used to calculate relative differences in feeding responses. Data was analyzed with Two-way ANOVA.

### Lifespan assays

To assess the longevity, one-day-old mated flies were transferred to fresh food vials every 5 days, with more frequent transfers as mortality increased. Dead flies and escapers were recorded at each transfer. Multiple vials were maintained per genotype as technical replicates, with independent biological replicates performed for each genotype.

For adult-stage-specific Rheb knockdown, the *cg-Gal4; tub-Gal80^ts^* system was used to drive fat body-specific RNAi. Eggs collected over a 4-h window were maintained at 18°C. First-instar larvae collected at 48 h after egg laying (AEL) were transferred in groups of 50 to vials containing standard cornmeal–yeast–agar medium and maintained at 18°C throughout development. Upon eclosion, flies were transferred to fresh food vials and shifted to 29°C to induce adult-stage-specific Rheb knockdown (Hackney et al., 2012).

To assess the effects of increased dietary protein on lifespan, freshly eclosed flies were maintained at 25°C on standard adult diets supplemented with four times the control yeast content. Control flies received a standard adult diet. Survival was monitored as described above. Log rank analysis was performed to assess the statistical significance.

### Climbing assay

Climbing ability was evaluated using a negative geotaxis assay. At 8-day old and 30-day old flies were transferred to long assay vials and allowed to acclimatise for 10 min. The vials were then tapped three times in an arrhythmic manner, and the number of flies that climbed above a height of 5 cm within 3 s was recorded. Each assay was performed in triplicate, with an interval of approximately 3 min between successive trials. (Madabattula et al. 2015). Data was analyzed with Two-way ANOVA.

### RNA extraction and quantitative real-time PCR (qRT-PCR)

Five larvae per set or ten adult flies per set were flash-frozen as per required age in liquid nitrogen and total RNA was isolated from them using the TriZolⓇ Reagent (Cat. #15596018) as per the manufacturer’s instructions, and pelletted using phenol-chloroform-isopropanol method. Any contaminating DNA was degraded with the help of a Qiagen RNase-Free DNase (Cat. #79256) set as per the manufacturer’s instructions.

The amount of RNA used for cDNA synthesis across samples was normalised and synthesized using the PrimeScript™ reverse transcription kit (Takara Bio). Quantitative real-time PCR was performed using TB Green® Premix Ex Taq™ II (Tli RNase H Plus; Cat. #RR820A, Takara Bio) and a final primer concentration of 6.25micromolar was prepared for running the RT-PCR. The Ct output was measured using Bio-Rad CFX96™ and the relative gene expression was calculated using the 2^-ΔΔCt^ method, with expression normalised to the reference gene (act5c for larvae and rp49 for adults) and relative to the appropriate control group. Each sample had its own technical triplicates, and multiple independent biological replicates (as mentioned in figure legends) were used for statistical analysis on ΔΔCt values of control and experimental genotypes. The sequences of the primers used:

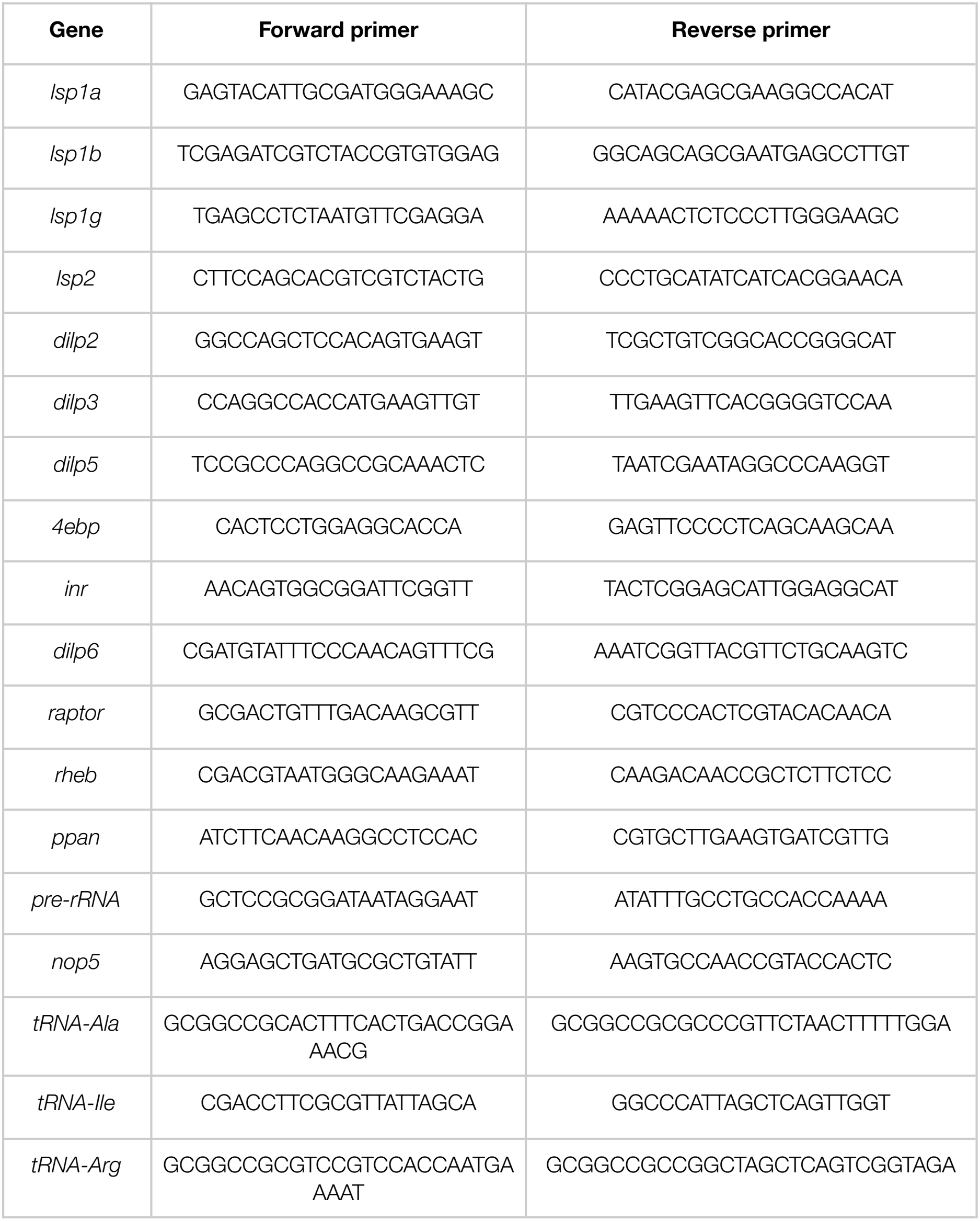
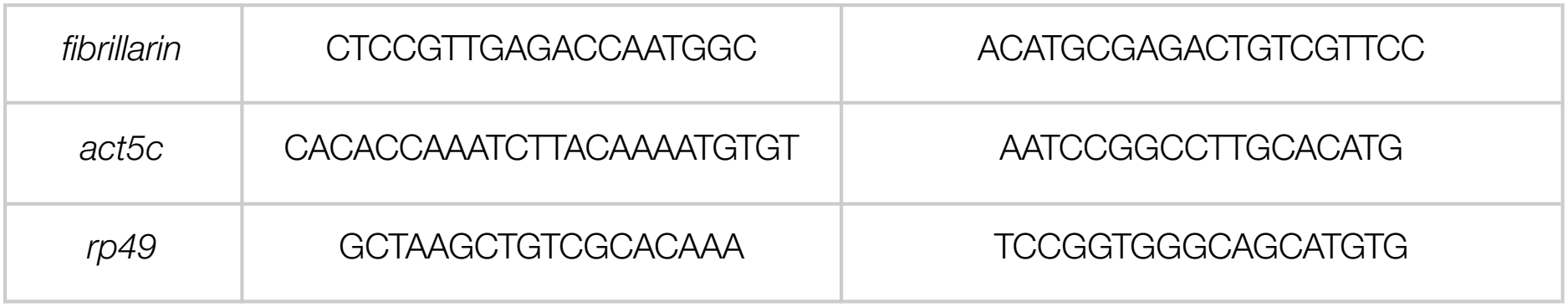

### Western blotting

Each set of western corresponds to five larvae or 7 adult flies of desired genotype flash frozen and powdered in liquid nitrogen then denatured with 2X Laemmli Sample Buffer (BioRad# 1610737) mixed with *№*-mercaptoethanol (Sigma# M3148 in 1:20 concentration), heated for 5mins at 95℃, centrifuged to settle debris and loaded onto 10% SDS gel. After transferring onto PVDF membrane (Biorad#162-017), the blots were incubated with primary antibody overnight and then subjected to HRP-conjugated secondary antibody for 2 hours at room temperature. The blot was probed for proteins of interest using ImmobilonⓇ Western chemiluminescent HRP substrate (Millipore, cat.no. WBKLS0050). Signal quantification was performed using Fiji (ImageJ) software. Antibody details are as follows:

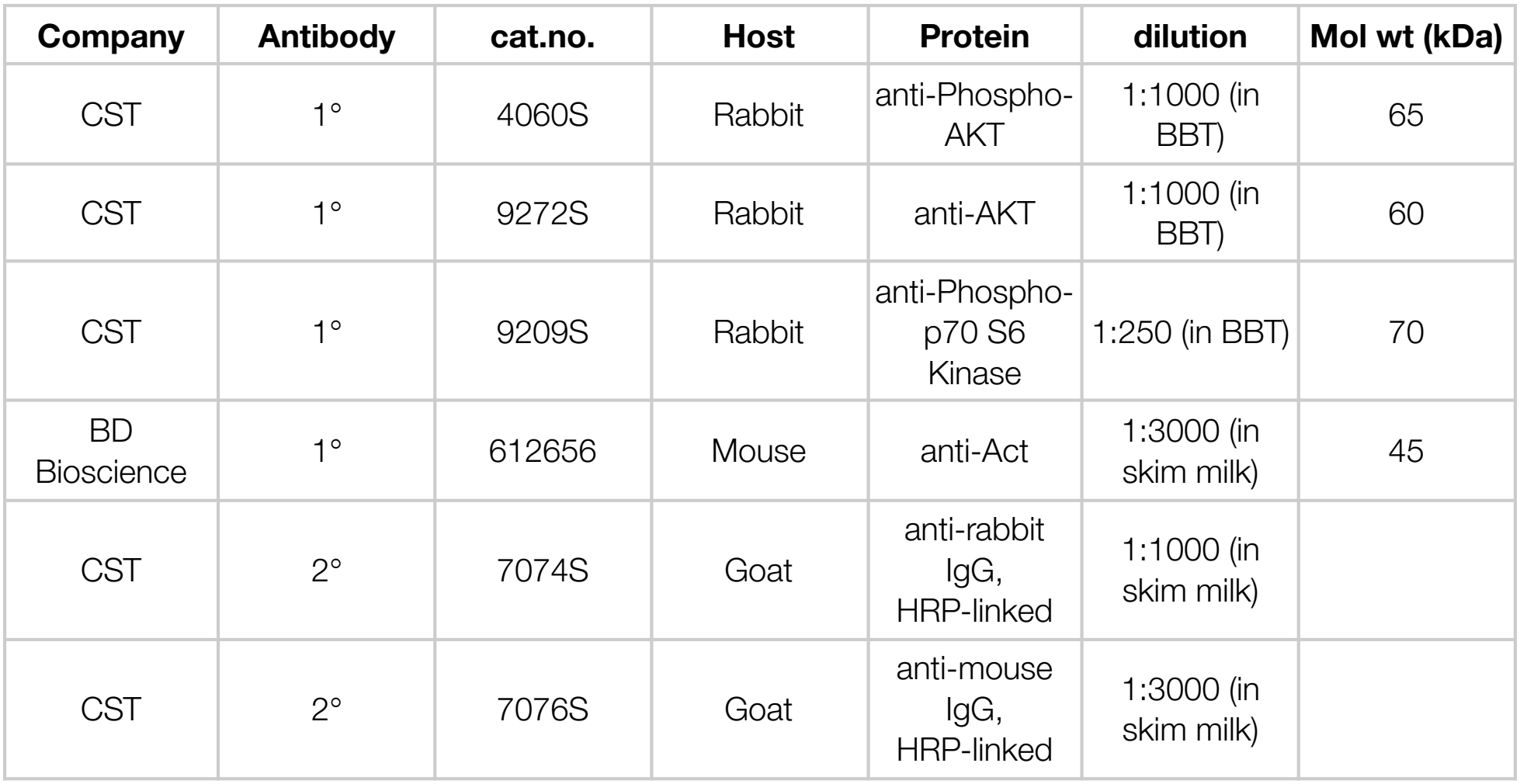

| **Company** | **Antibody** | **cat.no.** | **Host** | **Protein** | **dilution** | **Mol wt (kDa)** |
|---|---|---|---|---|---|---|
| CST | 1° | 4060S | Rabbit | anti-Phospho-AKT | 1:1000 (in BBT) | 65 |
| CST | 1° | 9272S | Rabbit | anti-AKT | 1:1000 (in BBT) | 60 |
| CST | 1° | 9209S | Rabbit | anti-Phospho-p70 S6 Kinase | 1:250 (in BBT) | 70 |
| BD Bioscience | 1° | 612656 | Mouse | anti-Act | 1:3000 (in skim milk) | 45 |
| CST | 2° | 7074S | Goat | anti-rabbit IgG, HRP-linked | 1:1000 (in skim milk) |  |
| CST | 2° | 7076S | Goat | anti-mouse IgG, HRP-linked | 1:3000 (in skim milk) |  |

### Immunohistochemistry

For staining the IPCs about 10 larvae (third instar wandering) were used to dissect the brains in ice-cold 1X PBS (Cat. no. P4417 from Sigma-Aldrich) per genotype for each experiment. For PH-domain stainings with tGPH (*alphaTub84B-GFP::PH*, BL#8164) construct, 10 larvae were dissected for their salivary glands. The dissections were repeated independently and the number of replicates (n) is mentioned in the figure legends.

The tissue samples were fixed using 4% PFA (Cat #P6148 from Sigma-Aldrich) at room temperature for 20 min. After appropriate washes and blocking treatments the samples were incubated with primary antibody overnight at 4°C. Post-primary washes, incubated with secondary antibodies at room temperature for 2 h. The antibody information is tabulated below. Samples were then mounted onto slides in mounting media (prepared with n-propyl galate and glycerol in PBS).

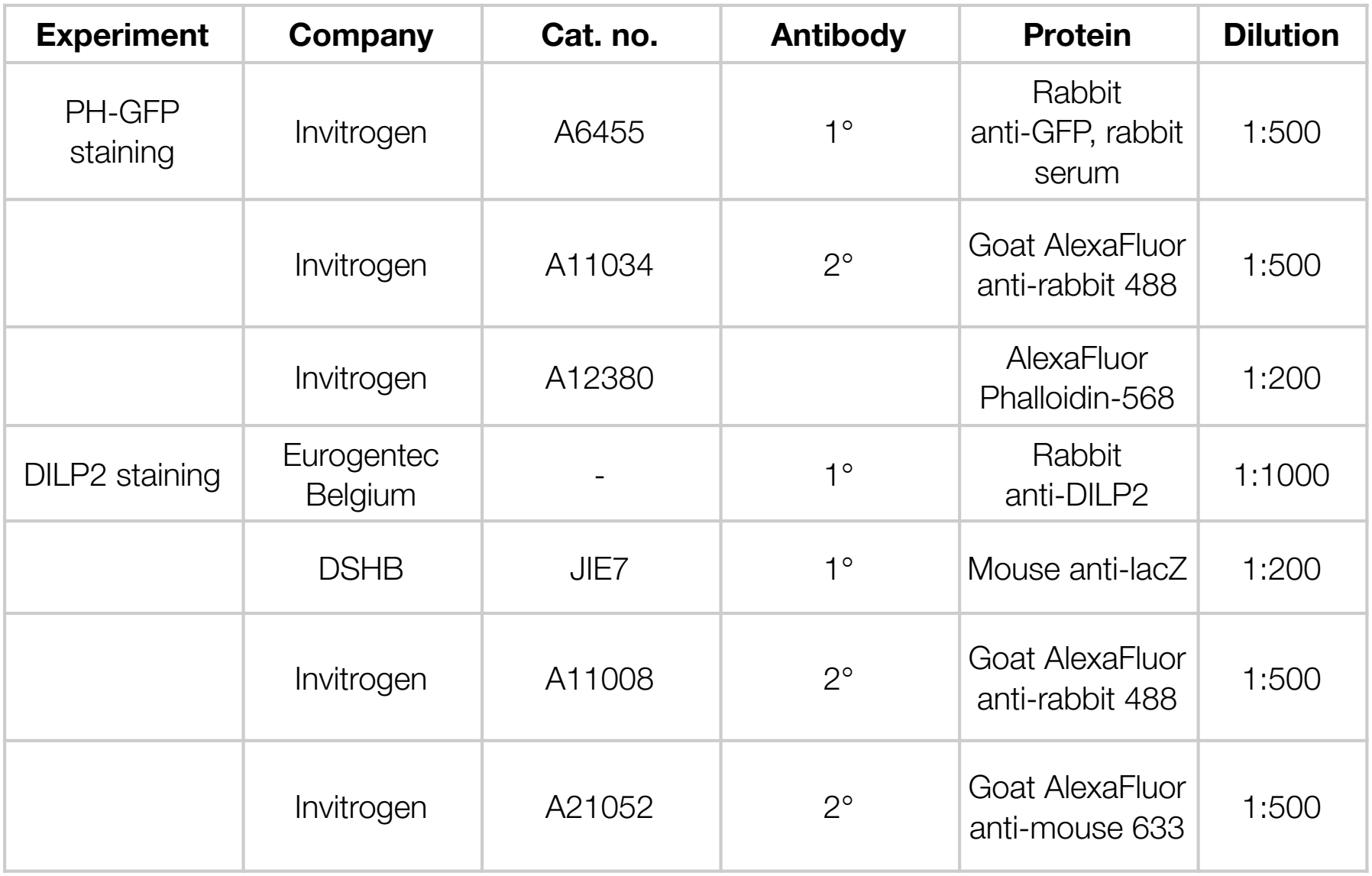

### Nascent protein synthesis assay

Nascent protein synthesis in Drosophila melanogaster larval fat-body tissue was assessed using the Click-iT™ Plus OPP Alexa Fluor™ 594 Protein Synthesis Assay Kit (Thermo Fisher Scientific, C10457), following the protocol described by Kiparaki and Baker (2023), with modifications for larval fat-body tissue. OPP is a puromycin analogue that gets incorporated into nascent polypeptide chains during active translation, resulting in premature termination of protein elongation. The incorporated OPP contains an alkyne group that allows its detection through a copper-catalysed azide–alkyne cycloaddition (click) reaction. Following OPP labeling, the tissues were fixed and permeabilized, and the incorporated OPP was detected using the Alexa Fluor 594 azide reagent supplied with the kit, according to the manufacturer’s instructions. The tissues were subsequently counterstained with DAPI (provided in the kit) to visualize nuclei and mounted for fluorescence imaging. Fluorescence images were acquired using a confocal microscope, with Alexa Fluor 594 and DAPI signals used for subsequent quantification (Kiparaki and Baker 2023).

### Immunofluorescence imaging and image analysis

The tissues (brain, salivary and fat body) were imaged using Leica Stellaris 5 upright confocal microscope and processed using Fiji (ImageJ) software. For the PH-GFP assay, to quantify the spatial confinement of membrane-associated fluorescence, a full width at half maximum (FWHM)-based image analysis approach. In a single optical section of each larval salivary gland field, line selections were drawn perpendicular to the plasma membrane in the GFP channel and the corresponding fluorescence intensity profiles were extracted. For each line profile, FWHM was calculated relative to the local cytoplasmic baseline from the outermost 20% at each end, and averaged valid widths per cell was implemented using a custom macro script in Fiji (ImageJ) generated with the assistance of Claude (Anthropic). The FWHM values were compared between controls and experimental samples. Lower FWHM values represented a more spatially restricted distribution of membrane-associated PH-GFP fluorescence, implying higher InS status.

For OPP assay, a region of interest (ROI) would be selected for the average intensity projection for the substack of 3 slices per sample and the corrected total cell fluorescence was calculated using the formula: Corrected total cell fluorescence = Integrated Density − (ROI of selected cell × Mean fluorescence of background readings). The CTCF values were compared between controls and experimentals.

## ACKNOWLEDGMENTS

We are indebted to Pierre Leopold and Luca Valzania for the QUAS-*lsp1a* lines. This work was supported by intramural funds from IISER Thiruvananthapuram. This work was also supported by a Ramanujan Fellowship to JV from SERB-DST; Extra Mural Research (EMR) Grant from SERB-DST to JV; Core Research Grant (CRG), SERB-DST/ANRF; and Research Grant under Scheme for Transformational and Advances Research in Sciences (STARS 2.0), by Ministry of Education (MoE). We also thank IISER TVM for providing a PhD fellowship to AR. We thank the School of Biology for various common facilities. We acknowledge the aid of Grammarly, Google Docs and ChatGPT (OpenAI) for spelling corrections, grammar corrections and minor refining of the parts of the text and Claude (Anthropic) for assistance with drafting and debugging the Fiji image analysis scripts. Authors also appreciate Anjana R, Anupama KJ, Jitika Sanjay Bhatta and Gayathri Binu for their assistance with fly work during their master’s thesis project.

## AUTHOR CONTRIBUTIONS

Conceptualization: AR and JV; Methodology: AR, JV; Investigation: AR; Data acquisition: AR, AA; Data analysis: AR, AA; Writing – original draft: AR; Writing – review & editing: JV; Supervision: JV; Funding acquisition: JV

