## Supplemental materials, legends and figures for "LSP1 links amino acid storage to developmental growth, stress adaptation and adult longevity in *Drosophila*"

### SUPPLEMENTARY INFORMATION

#### Methodology

##### Developmental timing:

Embryo collection cages were set up with apple juice-agar plates for a four-hour window, and freshly hatched larvae were collected after 24 hours, selecting against balancer if required. 50 larvae per food vial were collected and tracked for developmental progression to record the number of new pupae formed at every four-hour interval until all larvae pupated. A pupariation time graph was plotted as pupariation percentage vs. hours after egg laying.

#### Supplementary figures

##### Figure S1: Larval serum proteins regulate organismal size and metabolic homeostasis.

**S1A.** Developmental timing plotted as the percentage puparium formation versus hours post hatching [n = 3, 190 control and 141 Lsp1 knockdown pupae were measured for their developmental timing]. **S1B.** Transcript abundance represented as fold change with respect to *act5c* ($2^{\text{-ddCt}}$) of *lsp1alpha, lsp1beta, lsp1gamma* and *lsp2* in control versus *Lsp1* knockdown larvae normalised to control average [n= 4]. **S1C.** Body weight per fly (in mg) of control versus Lsp1 knockdown with independent UAS-$Lsp1b^{RNAi}$ responder line (#BL27042) driven by CgGAL4 [$n \geq 11$, each data point is the average weight of independent groups of 30 flies weighed, $p = 0.001$] **S1D and S1E.** Body weight per fly (in mg) of control versus independent knockdown of *Lsp1alpha Lsp1gamma, Lsp2* ($n \geq 5$, each data point is the average weight of independent groups of 30 flies weighed) and also combined knockdown of Lsp1 and Lsp2 ($n \geq 5$, $p = 0.0037$ ). **S1F.** Body weight per fly (in mg) of flies abstained by crossing Lpp-GAL4 driver line (BL#84317) with $w^{1118}$ and $Lsp1b^{RNAi}$ (VDRC#35583) [n = 4, each data point is the average weight of 30 flies measured, $p < 0.0001$].

All data is represented as average with error bars showing SEM. ***Fig S1B*** *was analysed using two-tailed Paired t-test on ddCt values between controls and experimental for every gene,* ***Figs S1C, E, F*** *were analysed using Welch’s t-test.* ***Fig S1D*** *was analysed using Ordinary One-Way ANOVA followed by Dunnett’s test for single pooled variance for multiple comparisons. Statistically significant differences are designated based on p-values, as* * *if* $p < 0.05$, ** *if* $p < 0.01$, *** *if* $p < 0.001$, **** *if* $p < 0.0001$ *and ns if not significantly different.*

#### Figure S2: LSP1 downregulation promotes growth and survival during nutrient stress.

**S2A and S2B.** Body weight per fly (in mg) of flies eclosed from *CgGAL4* control larvae reared in normal diet (NPD) versus control and *Lsp2 knockdown* [$n \geq 4$] *and* combined knockdown of Lsp1and Lsp2 [$n \geq 6$] larvae reared in low protein diet (LPD marked grey) during development. **S2C.** Transcript abundance represented as fold change with respect to *act5c* as house keeping control ($2^{\text{-ddCt}}$ values) of *lsp1alpha, lsp1beta, lsp1gamma* and *lsp2* in control versus $\text{Lsp1alpha}^{OE}$ larvae normalised to control average [$n = 3$].

All data is represented as average with error bars showing SEM. ***Figs S2A and S2B*** *were analysed using Ordinary One-Way ANOVA the effects of NPD and LPD on adult fly weight followed by Tukey’s HSD post-hoc test for multiple comparisons.* ***Fig S2C*** *was analysed using Paired t-test between ddCt values of controls and experimentals for every gene. Statistically significant differences are designated based on p-values, as * if $p < 0.05$, ** if $p < 0.01$, *** if $p < 0.001$, **** if $p < 0.0001$ and ns if not significantly different.*

#### Figure S5: LSP1 regulates adult physiology and metabolic homeostasis

**S5A. and S5B.** Triglyceride to protein ratios of control versus *Lsp2* knockdown flies [$p = 0.0094$] and Lsp1 and Lsp2 combined knock down flies [$p < 0.0001$] normalized to average of controls (in percentage). [$n \geq 11$ for the 3 genotypes]. **S5A’and S4B’** Starvation stress response curve of control versus *Lsp2* knockdown flies and Lsp1 and Lsp2 combined knock down flies under chronic starvation plotted as percentage flies alive versus time post starvation (in hours) [$n_{control}=7$, 111 flies, $n_{L2RNAi}=6$, 93 flies, $n_{Lsp1RNAi,Lsp2RNAi}=5$, 76 flies]. **S5C.** Body weight per fly (in mg) of flies measured at $T_0$ and $T_{late}$ of starvation [$n \geq 4$]. **S5D and S5E.** Longevity plot of control versus *Lsp2* knockdown flies [$n = 9$, 94 control flies and 113 *Lsp2* knockdown flies] and control versus *Lsp1 and Lsp2* knockdown flies [$n \geq 9$, 138 control flies and 81 *combined* knockdown flies] **S5D’ and S5E’.** Climbing ability measured as a proxy for neurodegeneration compared between young and old age plotted as percentage flies that climbed 5cm in 3 seconds. [$n \geq 27$]

All data is represented as average with error bars showing SEM. ***Figs S5A and S5B*** *were analysed using Welch’s t-test* ***Fig S5D*** was assessed using log-rank analysis. ***Figs S5C, S5D’, S5E’*** *was analysed using Two-Way ANOVA followed by Tukey’s HSD post-hoc test for multiple comparisons. Statistically significant differences are designated based on p-values, as * if $p < 0.05$, ** if $p < 0.01$, **** if $p < 0.0001$ and ns if not significantly different.*

**Figure S6. LSP1 deficiency reduces TOR signalling but does not affect insulin signalling in adult flies**

**S6A.** Longevity plot of control and *Lsp1 and Lsp2* combined knockdown flies reared on normal food (100%) versus flies reared on 2X times yeast content (400%) [n ≥ 6, 71 control flies and 109 knockdown flies were fed on 2X Yeast diet while ample control and knockdown flies were also maintained parallelly in 1X Yeast as internal controls] **S6B and S6C.** Transcript abundance represented as fold change with respect to *rp49* as house keeping control ($2^{-ddCt}$ values) of *dilp2,dilp3, dilp5* and *inr, 4ebp, dilp6* transcript levels measured in control versus Lsp1 knockdown adults normalised to average of fold-change in controls [n ≥ 3] **S6D and S6E.** Representative immunoblot image of phospho-akt total-akt and actin of control versus Lsp1 knockdown adults and phospho-akt - takt ratios quantified across biological replicates normalised to average of controls. [ n = 4 ]

All data is represented as average with error bars showing SEM. ***Fig S6A*** was assessed using log-rank analysis. ***Figs S6B and S6C*** *were analysed using Paired t-test between ddCt values of controls and experimentals for every gene.* ***Fig S6E*** *were analysed using Welch’s t-test. Statistically significant differences are designated based on p-values, as* * *if* $p < 0.05$, ** *if* $p < 0.01$, *** *if* $p < 0.001$, **** *if* $p < 0.0001$ *and ns if not significantly different.*

**S1A**

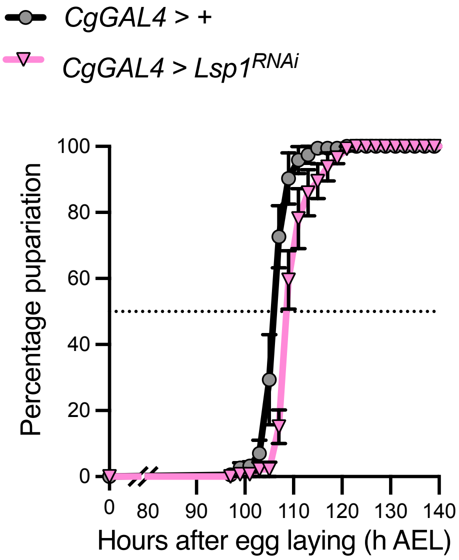


**S1B**

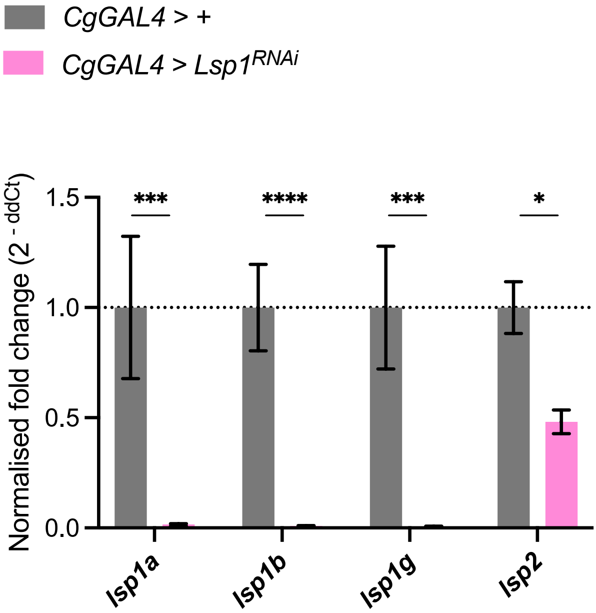


**S1C**

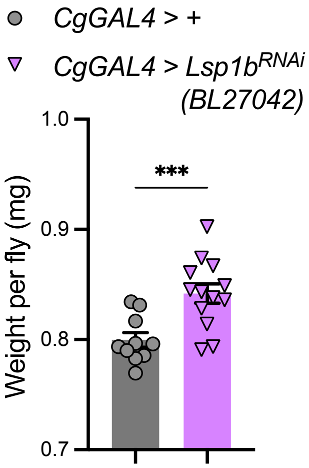


**S1D**

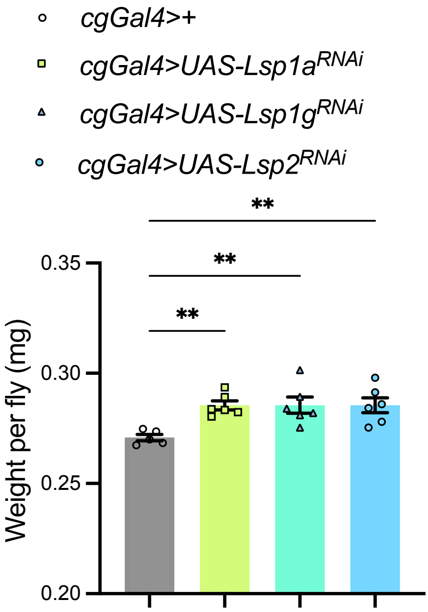


**S1E**

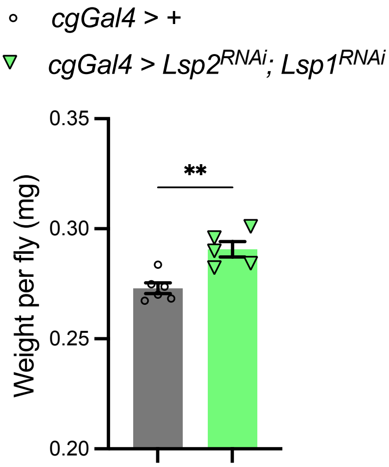


**S1F**

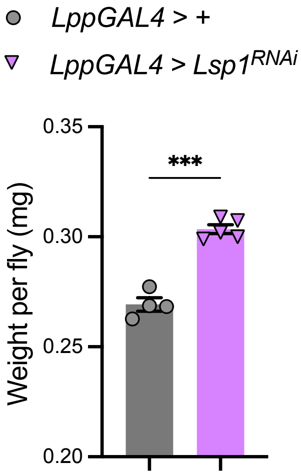

**S2A**

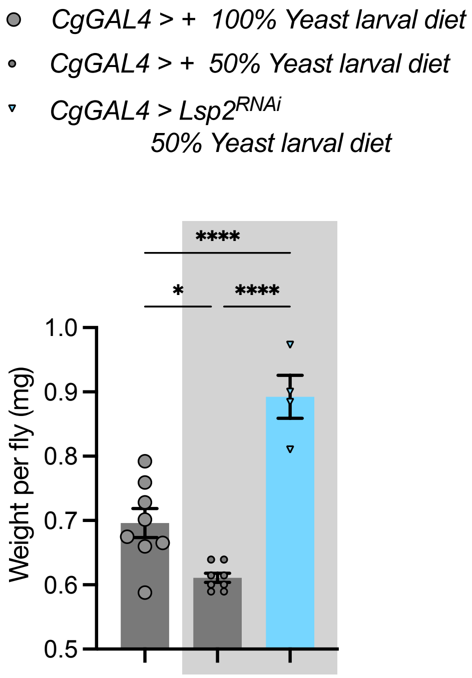

CgGAL4 > + 100% Yeast larval diet
CgGAL4 > + 50% Yeast larval diet
CgGAL4 > $Lsp2^{RNAi}$ 50% Yeast larval diet
Weight per fly (mg)
1.0
0.9
0.8
0.7
0.6
0.5
****
*
****


**S2B**

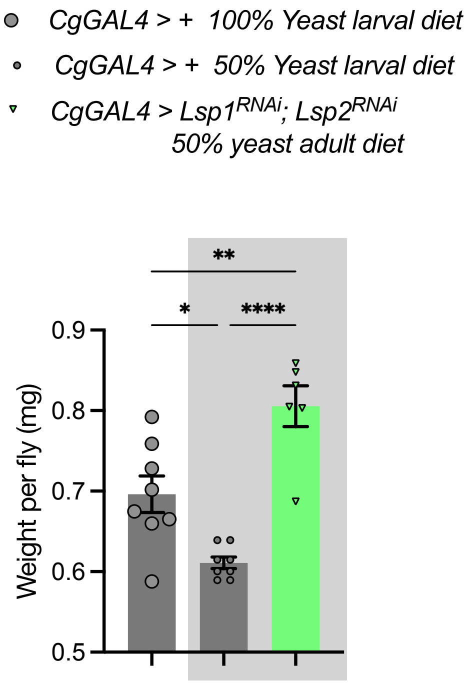

CgGAL4 > + 100% Yeast larval diet
CgGAL4 > + 50% Yeast larval diet
CgGAL4 > $Lsp1^{RNAi}$; $Lsp2^{RNAi}$ 50% yeast adult diet
Weight per fly (mg)
0.9
0.8
0.7
0.6
0.5
**
*
****


**S2C**

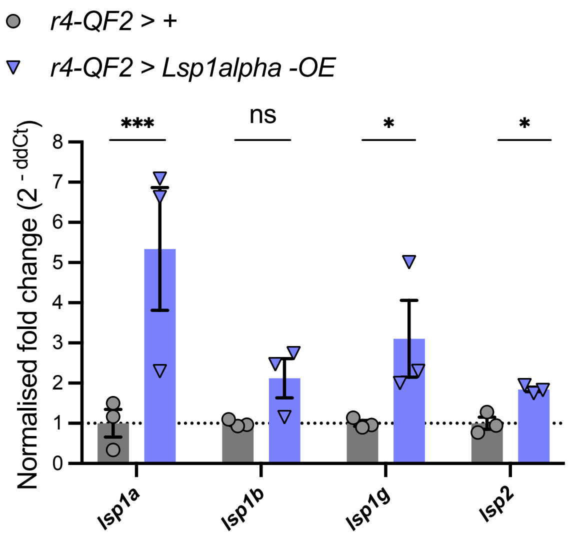

r4-QF2 > +
r4-QF2 > Lsp1alpha -OE
Normalised fold change ($2^{-ddCt}$)
8
7
6
5
4
3
2
1
0
***
ns
*
*
lsp1a
lsp1b
lsp1g
lsp2

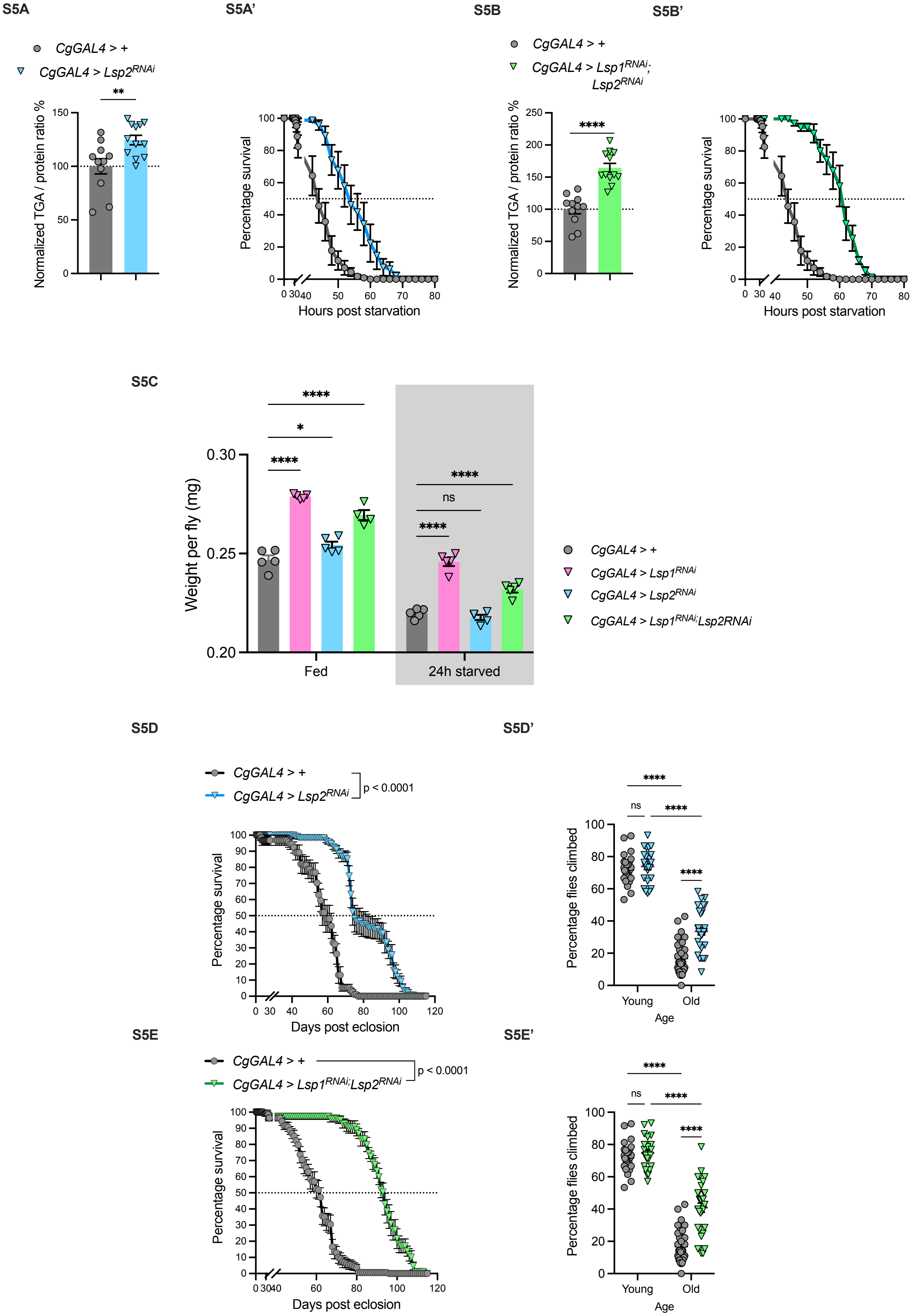


S5A
CgGAL4 > +
CgGAL4 > $Lsp2^{RNAi}$
**
Normalized TGA / protein ratio %
150
100
50
0

S5A’
Percentage survival
100
80
60
40
20
0
0 30 40 50 60 70 80
Hours post starvation

S5B
CgGAL4 > +
CgGAL4 > $Lsp1^{RNAi}$; $Lsp2^{RNAi}$
****
Normalized TGA / protein ratio %
250
200
150
100
50
0

S5B’
Percentage survival
100
80
60
40
20
0
0 30 40 50 60 70 80
Hours post starvation

S5C
Weight per fly (mg)
0.30
0.25
0.20
****
*
****
****
ns
****
Fed
24h starved
CgGAL4 > +
CgGAL4 > $Lsp1^{RNAi}$
CgGAL4 > $Lsp2^{RNAi}$
CgGAL4 > $Lsp1^{RNAi;}$Lsp2RNAi

S5D
CgGAL4 > +
CgGAL4 > $Lsp2^{RNAi}$
p < 0.0001
Percentage survival
100
90
80
70
60
50
40
30
20
10
0
0 30 40 60 80 100 120
Days post eclosion

S5D’
****
ns
****
****
Percentage flies climbed
100
80
60
40
20
0
Young
Old
Age

S5E
CgGAL4 > +
CgGAL4 > $Lsp1^{RNAi;}Lsp2^{RNAi}$
p < 0.0001
Percentage survival
100
90
80
70
60
50
40
30
20
10
0
0 30 40 60 80 100 120
Days post eclosion

S5E’
****
ns
****
****
Percentage flies climbed
100
80
60
40
20
0
Young
Old
Age

**S6A**

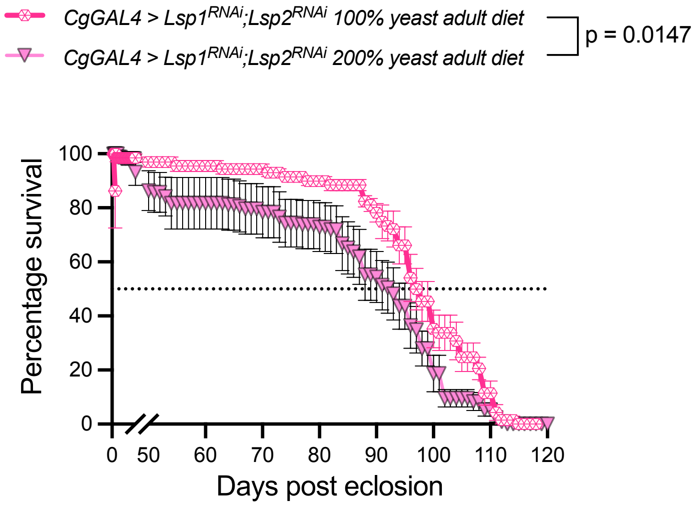


**S6B**

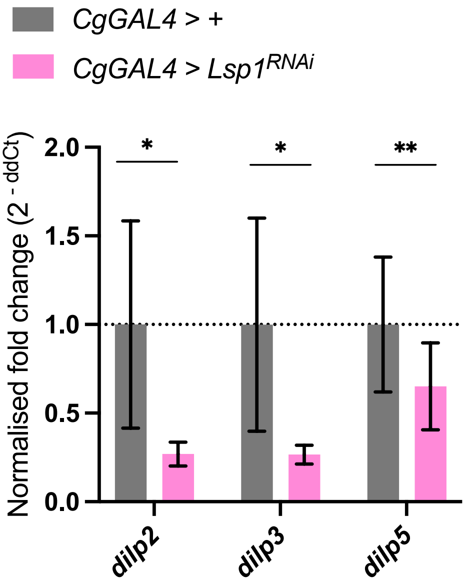


**S6C**

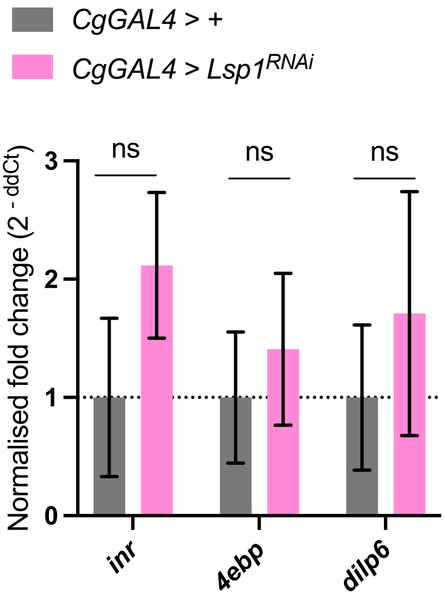


**S6D**

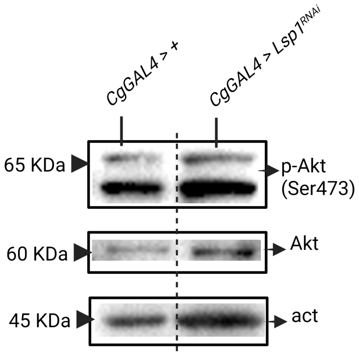


**S6E**

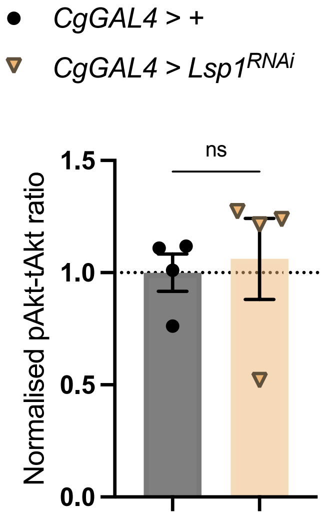
